# ProteoMaker: proteoform-centric *in silico* model of bottom-up proteomics data

**DOI:** 10.64898/2026.12.16.774726

**Authors:** Marie Locard-Paulet, Vasileios Tsiamis, Kristian Boje Nielsen, Eva Brombacher, Nina Demeulemeester, Konrad Krawczyk, Ludwig Lautenbacher, Veit Schwämmle

**Affiliations:** Novo Nordisk Foundation Center for Protein Research, Faculty of Health and Medical Sciences, University of Copenhagen, Copenhagen N, Denmark; Univ Toulouse, CNRS, IPBS, Toulouse, 31077, France; Infrastructure Nationale de Protéomique, ProFI, UAR 2048, Toulouse, France; Department of Biochemistry and Molecular Biology, University of Southern Denmark, Odense, Denmark; Department of Biotechnology and Biomedicine, Technical University of Denmark, Lyngby, Denmark; Department of Clinical Biochemistry, Odense University Hospital, Odense, Denmark; Department of Clinical Research, University of Southern Denmark, Odense, Denmark; Institute of Medical Biometry and Statistics, Faculty of Medicine and Medical Center-University of Freiburg, Stefan-Meier-Straße 26, 79104 Freiburg, Germany; Centre for Integrative Biological Signaling Studies (CIBSS), University of Freiburg, Schänzlestraße 18, 79104 Freiburg, Germany; Spemann Graduate School of Biology and Medicine (SGBM), University of Freiburg, Albertstraße 19A, 79104 Freiburg, Germany; Faculty of Biology, University of Freiburg, Schänzlestraße 1, 79104 Freiburg, Germany; VIB-UGent Center for Medical Biotechnology, VIB, Technologiepark-Zwijnaarde 75, 9052 Gent, Belgium; Department of Biomolecular Medicine, Ghent University, Ghent, Belgium; Department of Applied Mathematics, Computer Science and Statistics, Ghent University, Ghent, Belgium; Current address: Health Services Research, Sciensano, Juliette Wytsmanstraat 14, 1050 Elsene, Belgium; Department of Mathematics and Computer Science, University of Southern Denmark, Odense, Denmark; Computational Mass Spectrometry, Technical University of Munich (TUM), Freising, Germany

## Abstract

Bottom-up mass-spectrometry (MS)-based proteomics identifies and quantifies proteins and their modified forms (proteoforms) in a high-throughput and hypothesis-free manner. It provides deep coverage, but peptide-level quantities are not trivial to map back to protein and proteoform abundances, and there is no agreement in the field on how to best infer relative quantities from peptidoform signals. Moreover, bottom-up proteomics comprises a large variety of methodological approaches complicating estimating the impact of these onto both data analysis software performance and biological output. This analysis bottleneck can be explained by the lack of samples with known proteoform quantities, *i.e.* ground truth, to evaluate computational performances. ProteoMaker simulates bottom-up data from a user-defined proteoform ground truth, offering a transparent, controllable and highly customizable testbed to evaluate current limitations in bottom-up MS analysis pipelines, and enable new developments. We use it to evaluate the impact of wrong peptide identification on global peptide and protein quantification and show how this can be mitigated by increasing the number of peptides used for protein summarization, and to benchmark modification-site occupancy calculation from bottom-up data. Web application: https://computproteomics.bmb.sdu.dk/app_direct/ProteoMaker/ Source code: https://github.com/computproteomics/ProteoMaker/

## INTRODUCTION

Distinct forms of a gene product, such as variant isoforms containing specific sets of post-translational modifications (PTMs), are termed proteoforms^1^ and significantly contribute to the extensive size and functional capability of any proteome. It is now known that a multitude of proteoforms coexist in biological samples, and that proteoforms from the same gene may have different expression profiles and functions^2–4^. Unfortunately, the biological roles of proteoforms are too often ignored in current high-throughput proteomics analyses.

Bottom-up mass-spectrometry (MS) consists of the digestion of proteins into small peptides for their detection in a mass spectrometer. This method allows the relative quantification of tens of thousands of peptides that can contain PTMs without a priori knowledge on their specific localisation, and this decomposed set of peptide signals can ideally be integrated to describe a given proteoform. Their relative quantification remains challenging – sometimes impossible – since any peptide quantification represents the average signal for all the proteoforms that contain this peptide. A plethora of informatics tools are available to analyze bottom-up MS data, and many are still being developed to accommodate new analysis strategies and the development of new instruments^5^. They offer several strategies for summarizing peptidoform (peptide sequence with localised modification) into protein group quantities (protein summarization), which range from simple aggregation of the most intense peptide signals to more sophisticated models integrating multiple relative intensities^6^, with the option to exclude the non-protein-group-specific peptides (sequence shared between several protein groups present in the sample according to the results of the protein inference step). Diverse datasets and biological questions require different analytical assumptions, and algorithmic differences are difficult to benchmark without having access to complex samples of known proteoform composition.

This challenge is well illustrated by the current limits of phosphorylation sites occupancy calculation (also referred to as partial stoechiometry: proportion of proteins bearing a phosphorylation site in a given sample). Phosphorylated peptides have different physico-chemical properties than their non-modified counterparts, so their signals cannot be directly compared, and the results of phosphoproteomics analysis are limited to phosphorylated peptide fold changes between conditions. A fold change of 10 between two conditions – even when there is no difference at protein level – can correspond to very different changes in terms of proportion of the protein in the cell being phosphorylated (for example from 0.1% to 1%; or from 10% to 100%). Knowing these sites’ occupancies is paramount to fully understand modification-driven biological processes, and in theory, it can be calculated provided that (i) the modified peptide, (ii) the same peptide without modification (counterpart) and (iii) other peptides of the protein have been quantified^7^.

In practice, this occupancy estimation is very difficult due to experimental and analytical challenges. It has been done for more than a decade, first using metabolic labelling (SILAC)^8^ and then label-free quantification^7,9^, but can so far only be performed on very deep phosphoproteomics data sets. A strong limitation to the method is that large variance of low-signal peptidoforms can result in arbitrary high fold changes between conditions and have a huge impact on the occupancy calculation. Also, occupancy estimation assumes a measurable difference of occupancy between the two conditions, and that there is only one proteoform contributing to the phosphorylated peptide and its counterpart signal. The case of having more than two proteoforms might not be valid in a rigorous derivation. In practice, although occupancy should be confined between 0 and 1, it can fall outside of this range when it is calculated from bottom-up experimental data. Unfortunately, the lack of ground truth data sets with known proteoform composition prevents us from evaluating our ability to infer phosphorylation sites occupancy from phosphoproteomics data.

In this context, *in silico* generation of synthetic data sets from a fully known ground truth (composition and relative quantity of the proteoforms in the synthetic sample), with fully controlled biases that could mimic experimental and instrumental variability, is an attractive option for algorithms benchmarking. This involves simulating MS data and proteoform variations computationally, which allows for complete control over simulated experimental conditions, knowledge of the true proteoforms present, and the ability to explore a wide range of different scenarios. Another advantage of highly customizable *in-silico* experiments is the ability to obtain complete information about what happens during the simulation. In addition, the complexities of the full pipeline, such as the presence of multiple proteoforms, the number of experimental conditions, variance between replicates, and mass spectrometry parameters, can be controlled. A fully synthetic pipeline could streamline the development of analysis tools for bottom-up quantitative data analysis^10^, and allow for rigorous testing and evaluation of proteoform detection methods.

Simulated data have been used for many years to support the development of genomics and transcriptomics data analysis pipelines^11^, and today single-cell expression simulators are developed to address specific challenges of single-cell RNAseq^12–18^. Several in-silico-generation pipelines have been developed to simulate bottom-up data from peptide and protein lists to MS output files (for example^19,20^, MSSimulator:^21^ Mspire-simulator:^22^; MaSS-Simulator:^23^, and to assess performances of downstream data analysis pipelines at peptide level^24,25^. To our knowledge, no tool exists for *in-silico* generation of bottom-up data sets from proteoform-level ground truth.

We believe that simulated data sets with known proteoform composition can delineate the limitations of current methods used for proteoform analysis of bottom-up MS data, and be used to improve current algorithms dedicated to the identification and quantification of proteoforms, such as site occupancy calculation. Here, we introduce ProteoMaker, a versatile tool available as R package and through a web application (<u>computproteomics.bmb.sdu.dk/app_direct/ProteoMaker/</u>), capable of generating bottom-up proteomics data with PTMs. It starts from an original data set composition (relative quantities of each proteoform) that is defined and known by users, and generates from it a final matrix of relative quantities of peptidoforms as coming from a bottom up data analysis pipeline. ProteoMaker offers a wide range of parameters that enable the simulation of data using empirical knowledge as well as machine learning. It allows for precise control over the proportion of each proteoform within the sample subjected to *in silico* MS analysis. Beyond tool development, such empirically-designed data can be explored to investigate the theoretical detectability and quantifiability of proteoforms under typical mass spectrometry experiments.

## RESULTS

### *In silico* data generation with ProteoMaker

ProteoMaker is available as both an R package and a Shiny web application. It generates from a list of protein sequences (FASTA file) a synthetic set of proteoforms and their relative quantities across samples (“ground truth”). Then, it reproduces *in silico* the steps of bottom-up MS analysis to output peptidoforms (modified and non-modified peptide sequences) MS signal in a tab-delimited format (Figure 1).

**Figure 1:**
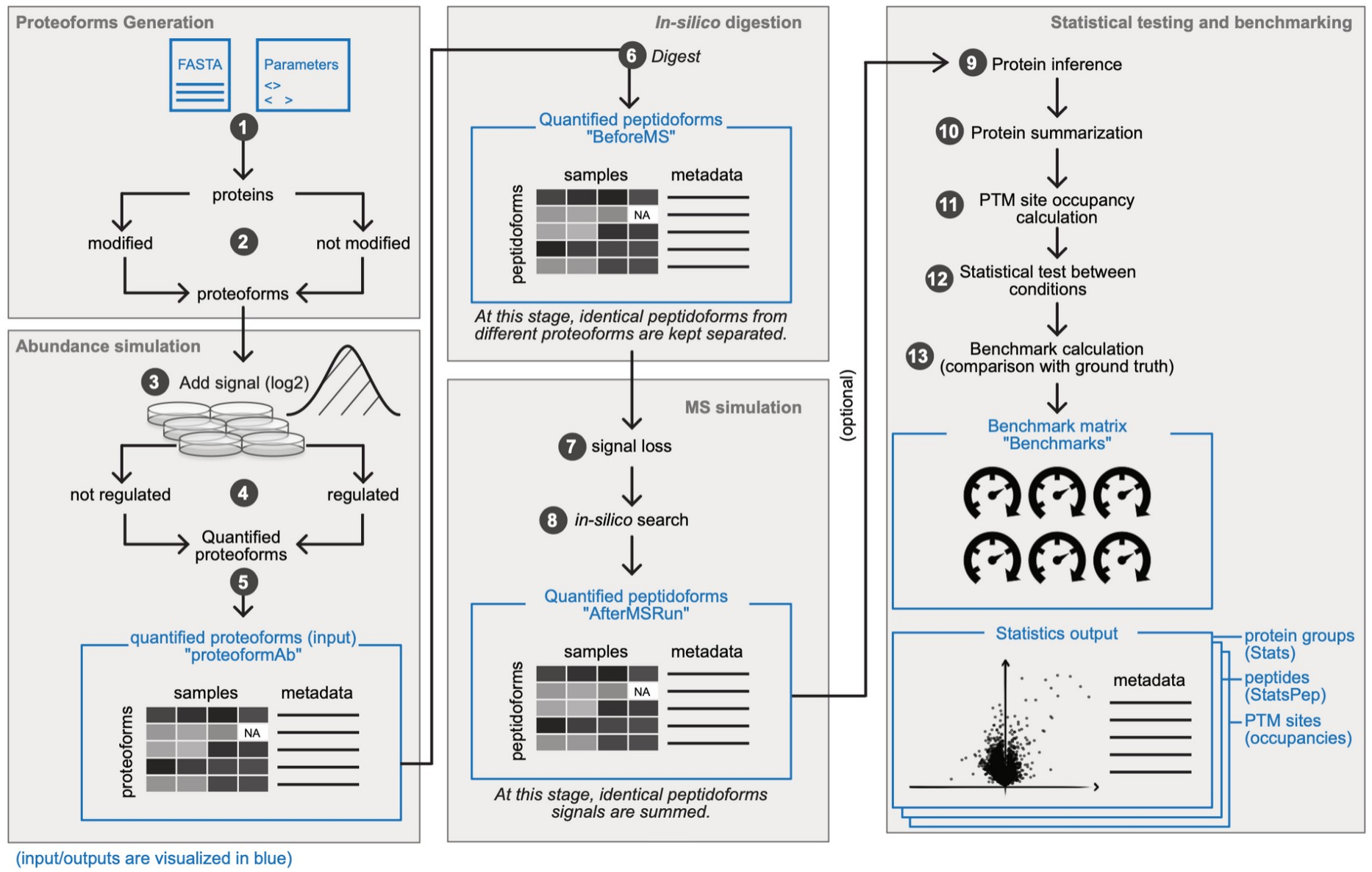
ProteoMaker pipeline. The input (FASTA file and parameters) and the main outputs of the pipeline are highlighted in blue. The peptidoforms and PTM sites in the outputs can be matched back with the proteoforms they originate from based on the simulation metadata. A detailed list of all the parameters with their associated default values can be found here: https://html-preview.github.io/?url=https://github.com/computproteomics/ProteoMaker/blob/main/vignettes/Parameters.html and as Supplementary Text 1.

First, ProteoMaker generates a list of proteoforms from a provided FASTA file with protein sequences, a portion of the proteins being modified by PTMs according to the input parameters (Fig. 1 steps 1 and 2). Then, each proteoform is attributed a signal that corresponds to its relative quantity in each simulated sample, with an error defined by the user. Absolute proteoform abundances are simulated by a lognormal distribution (Fig. 1 steps 3 to 5). Thus, each data set contains a ground truth on proteoform level, given by (i) proteoforms that are differentially expressed between different experimental conditions, and (ii) the amplitude of the abundance changes. This output is named “ProteoformAb”.

ProteoMaker was designed to simulate the steps of *in silico* peptide digestion and analysis, thus mimicking a “real life” MS experiment. This is started by proteoform digestion (Fig. 1 step 6) that allows a proportion of missed cleavages that can be tuned to reproduce different missed-cleavage distributions observed experimentally ^26,27^.

The digestion output contains all *in-silico*-digested peptidoforms according to the digestion parameters defined by the user, with metadata containing the information of what proteoform of ProteoformAb it corresponds to. At this stage, the quantities of the peptidoforms are the same as the ones of the corresponding proteoforms in the ground truth table. These peptidoforms are then subjected to further sample preparation and MS analysis *in silico*. Simulated data acquisition can be controlled through multiple parameters that determine the noise and loss from sample preparation and instrument, the stochasticity of tandem-MS in data-dependent analysis, and the loss of less abundant and less detectable peptidoforms (Fig. 1, step 7). All the parameters are documented in https://html-preview.github.io/?url=https://github.com/computproteomics/ProteoMaker/blob/master/vignettes/Parameters.html and as Supplementary Text 1. False identifications are then modeled by randomly selecting a defined percentage of the peptidoform identities from the full space of possible peptidoforms from the FASTA file (Fig. 1 step 8).

In the end, ProteoMaker returns a table with synthetic log-transformed MS signals for each peptidoform in each sample after *in-silico-*mimicked sample preparation and MS analysis (AfterMSRun). The output table from ProteoMaker contains peptidoform quantities, which can be further processed through a data analysis pipeline that performs protein inference and summarization (several algorithms are available) to provide output at the protein-group level (Fig. 1 steps 9 to 10), PTM site occupancy calculation (Fig. 1 step 11), and statistical analysis (Fig. 1 step 12).

From these results, a suite of more than 40 benchmarking metrics can be computed that capture performance characteristics across peptide sequences, peptidoforms, and protein groups (Fig. 1 step 13). These metrics quantify how accurately the simulated ground truth is recovered, taking into account identification quality, quantification accuracy, missingness, fold-change deviations, and statistical detection performance. They provide the basis for directly evaluating and comparing different pipeline configurations or parameter settings. A full overview of ProteoMaker benchmarking metrics is available here: https://html-preview.github.io/?url=https://github.com/computproteomics/ProteoMaker/blob/main/vignettes/Benchmarks.html and as Supplementary Text 2. This large range of parameters makes ProteoMaker highly customizable to simulate a variety of effects of all analysis steps from the experimental design to the results.

### Wrong peptide-to-spectrum matches impact protein relative quantification

ProteoMaker was used to explore the impact of misidentified peptide sequences on the relative quantification of protein groups. To do so, we first determined a set of parameters that can produce what we call a baseline data set that presents all characteristics of a classical bottom-up MS data set with two experimental conditions measured in triplicates (Suppl. Table 1). This baseline data set is composed of canonical Human Uniprot/SwissProt entries, and does not contain any modified protein. It can be used as a reference to test the impact of ProteoMaker parameters on the simulation output without the added noise from proteoforms. It generates a total 32,580 peptides matching 4,184 accessions quantified with accession-specific peptides only (calculated across all conditions and replicates, see Suppl. Table 2). Supplementary Figure 1 shows general data properties such as the distribution of the number of peptides per accession, the distribution of miscleavages and a comparison across samples.

It is common practice to allow for a 1% false discovery rate (FDR) of peptide-spectrum matches (PSMs), peptide, and protein identifications. In such cases, we know that protein group relative quantities are inferred from peptide quantities that are not all correct, and the presence of wrong identification impacts final results. ProteoMaker simulations can be used to assess the impact of incorrect peptide identifications on downstream analysis by introducing controlled rates of false identifications (here up to 10%) on the baseline data set (Fig. 2). For this analysis, we performed protein summarization using the median of all unique peptides for each protein accession. As anticipated, the inclusion of incorrect peptide identifications in the simulation led to a notable increase in the total number of reported proteins (Fig. 2A). Based on the information of the ground truth, we show that the proteins that appear when the wrong identification proportion increases in the simulations only have one or two unique peptides (Fig. 2A-B). Figure 2A shows that the number of proteins with at least one misidentified peptide (red area) increases with a higher number of wrongly identified peptides in the simulation. This leads to proteins deemed present without any peptide correctly detected, or proteins quantified with some peptides that may not share the same regulation pattern as the protein it is wrongly matched to.

**Figure 2:**
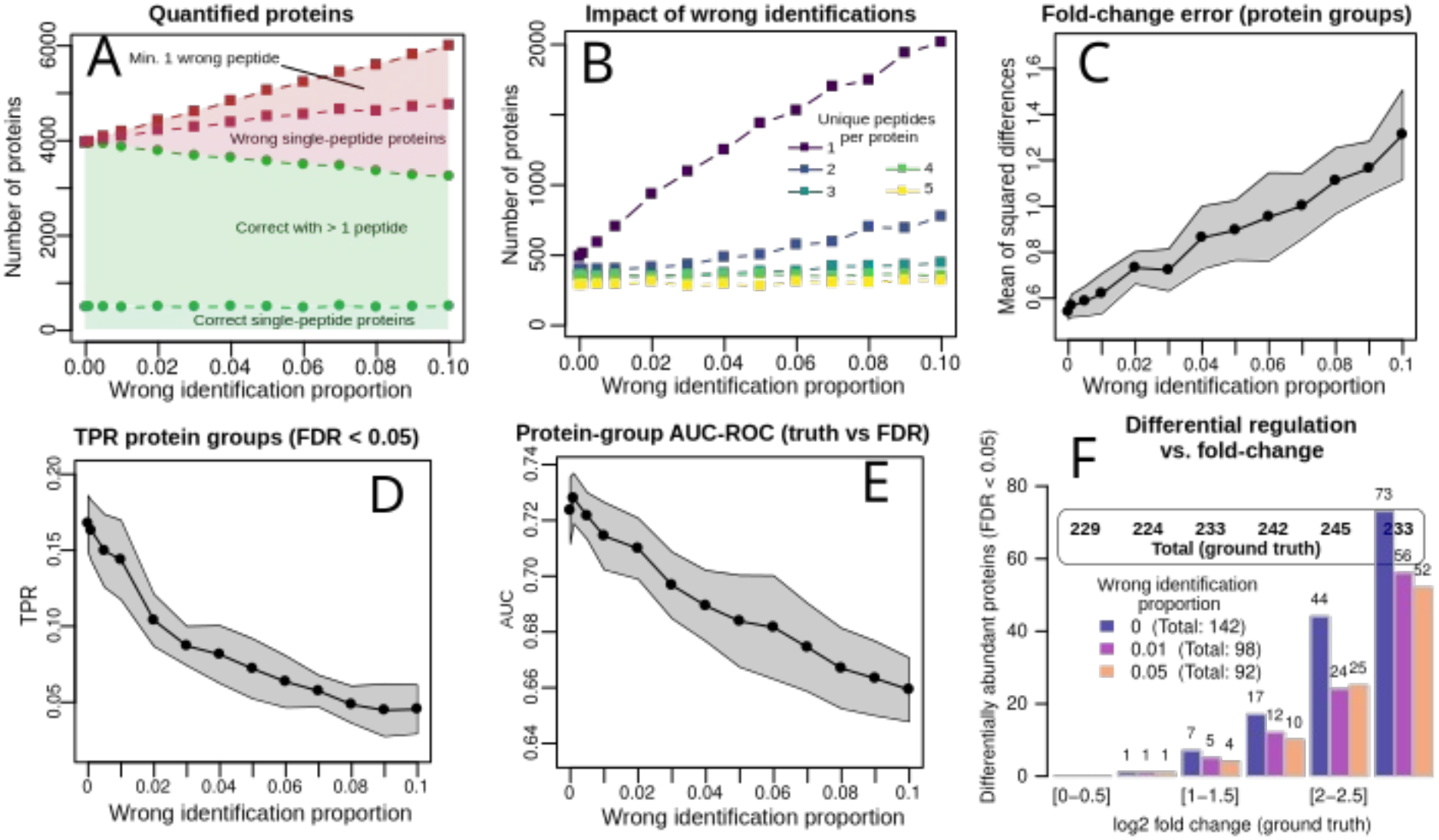
Wrong peptide identifications falsely increase protein numbers and have a negative impact on statistical tests for differential abundance, which compromises biological output. Thirteen different ProteoMaker simulations were performed with the baseline parameter set and an increasing proportion of wrong peptide assignments (wrong identification proportion) ranging from 0 to 10% (n = 10). Post processing was performed with the default parameters (Suppl. Table 3). **A**) Number of quantified proteins obtained for each wrong identification proportion. The green and red dots and area correspond to proteins quantified with correctly identified peptides exclusively; and proteins quantified with one or more wrongly identified peptides (according to ground truth), respectively. Single-peptide proteins denote proteins quantified with only one peptide. **B**) Number of proteins identified and quantified with 1 to 5 peptides across the different simulations. **C**) Deviation of logarithmic protein fold changes calculated from the simulation outputs based on the corresponding protein changes in the ground truth (mean of squared differences, only proteins with differential regulation in the ground truth). **D**) Proportion of proteins regulated in the ground truth among the proteins that have a statistical FDR ≤ 0.05 (TPR) in function of the wrong identification proportion set for each simulation. **E**) Performance of the statistical tests given by the AUC-ROC versus wrong identification proportion. **F**) Number of proteins that are regulated according to the ground truth and have a statistical FDR ≤ 0.05 for wrong identification proportions of 0, 0.01 and 0.05. The bins of log2-transformed fold changes according to the ground truth are indicated in the horizontal axis. The areas around the curves in C-E show the standard deviation of the benchmarking metrics over 10 simulations. A, B and F were generated with one representative simulation per parameter set.

The simulations show that a wrong identification proportion of 1% represents a reasonable compromise without too much loss. These results confirm that the presence of a protein in a sample should be backed up by more than one accession-specific peptide unless reliable prediction methods of protein FDR are used. Higher actual false identification rates, arising from more permissive FDR thresholds or underestimated FDRs, resulted in increased protein-level quantification errors due to a higher proportion of incorrectly identified peptides (Fig. 2C).

The baseline data set was generated to contain 20% of proteins with absolute log2-transformed fold changes distributed between 0 and 5. Their identities and fold-changes in the ground truth can be later used in the calculation of benchmarking metrics, such as the quantification error for all proteins (mean of squared residuals of fold changes according to the ground truth, only considering proteins with ground truth regulations, Fig. 2C), and true positive rates (TPRs) after applying statistical testing (TPR = number of regulated proteins according to the statistical analysis divided by the total number of known regulated proteins). ProteoMaker also calculates the area under the receiver operating characteristic curve (AUC-ROC), which estimates the balance between true and false hits after statistical analysis (higher value = better discrimination between ground-truth variant and the noise). Figures 2D-E show that the apparent gain in coverage due to wrong peptide identifications is accompanied by a sharp decline in the protein TPR, similarly to the decrease of the overall performance measured via the AUC-ROC. This was most probably due to the decrease of quantification accuracy, and could be mitigated by excluding proteins with only one accession-specific peptide as we will show in the next section.

Figure 2F shows that the statistical tests for differential abundance struggle to detect differentially regulated proteins with the lower fold changes. Using our analysis pipeline on this dataset, we only detect 1 regulated protein with a fold change below 2 (log2-transformed fold change of 1), and 50% of the proteins that pass the statistical threshold have a fold change above 5.6 (last bin). As expected, the presence of wrongly identified peptides drops the sensitivity of the analysis.

### Impact of different numbers of unique and shared peptides per protein on their signal summarization

Peptides shared between several proteins may have a signal that corresponds to the aggregated signal of those proteins. This uncertainty is a source of noise during protein signal summarization, and they are therefore often excluded. However, this strategy reduces the number of peptides that can be used to accurately estimate protein relative quantities, which can negatively impact protein quantification. Changing the minimum number of peptides that are used to uniquely identify a protein or a protein group is a common way to balance sensitivity (identifying more proteins or protein groups) with additional control of false identifications from multiple peptide identifications (higher evidence for a protein presence in the sample). To evaluate how including shared peptides affects downstream quantitative results, we summarized peptide abundances into protein group abundances by calculating the median signal of all (including shared peptides), or only protein-group-specific (i.e. unique) peptides. We then assessed multiple performance metrics across simulations, progressively increasing the minimum number of required unique peptides for protein-group summarization (Fig. 3).

**Figure 3:**
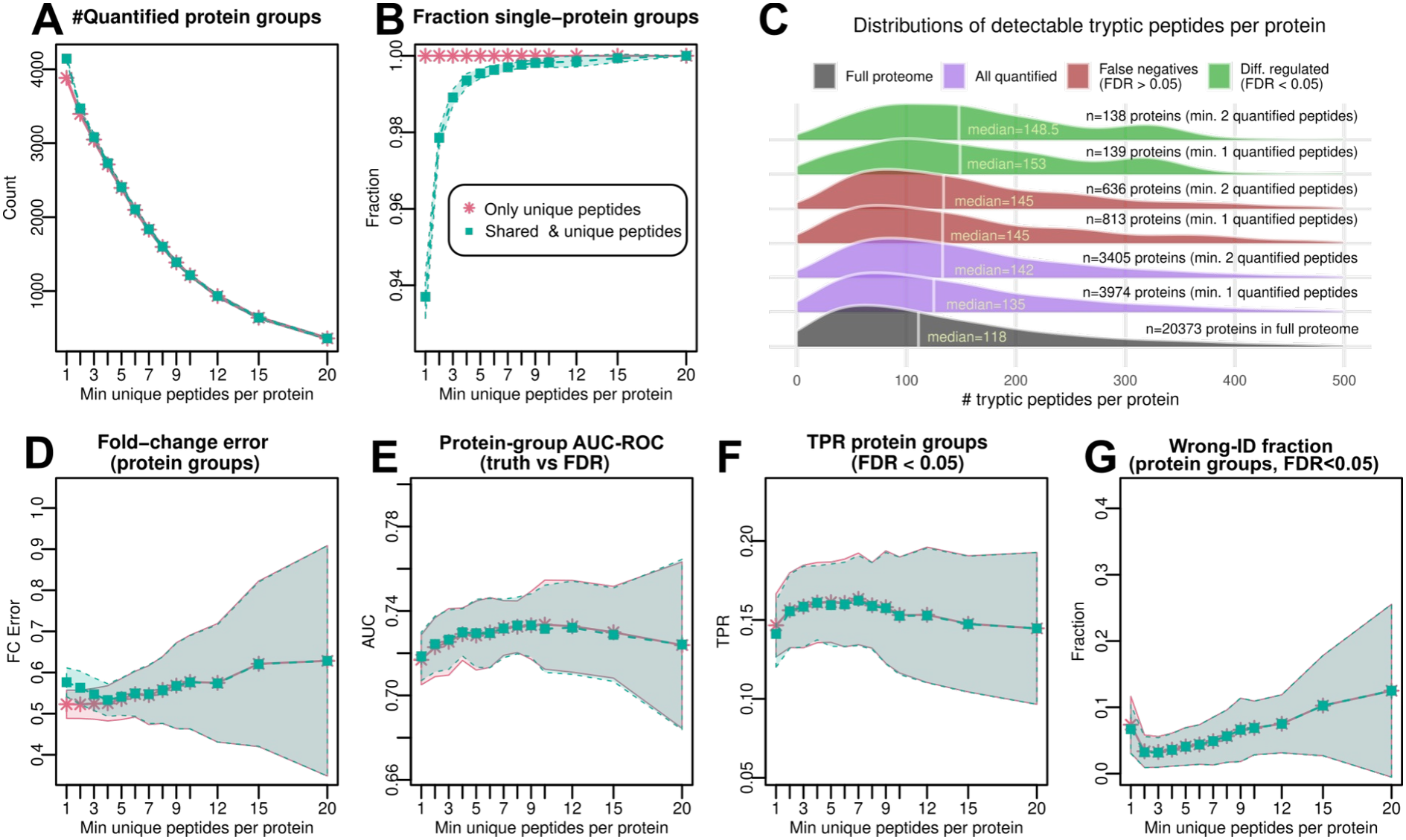
Effect of using different minimum numbers of peptides per protein group on statistical tests for differential abundance. This figure presents the output of 13 ProteoMaker simulations, taking the baseline parametrization and varying the minimum number of unique peptides required for protein identification (n = 10). Post-processing was performed using the baseline parameters (Suppl. Table 3), using only unique peptides (salmon) or shared and unique peptides (green) for protein inference/summarization. **A**-**B**) The number of quantified protein groups (A) and fraction of single-accession protein groups (B) obtained in the different simulations (mean and SD). **C**) Distribution of the maximum number of detectable peptides per protein in the set of protein accessions present in the ground truth; before and after statistical analysis (one representative simulation per minimum number of peptides). **D**) fold change error between the simulation output and the ground truth for each protein group (mean of squared residuals of protein groups with proteins undergoing ground truth changes). **E**) Performance of the statistical analysis of protein groups reported as the AUC-ROC. **F**) sensitivity of the statistical analysis (TPR). **G**) Fraction of protein quantified with at least one wrongly identified peptide.

As expected, increasing the minimum number of peptides necessary for protein identification led to a steep decline in the number of quantified protein groups, dropping from more than 4,000 protein groups with minimum one unique peptide to around 100 identified with 20 or more peptides (Fig. 3A). This decrease reflects the typical depth limitations of bottom-up MS, where many protein groups are identified by only a few group-specific peptides. Notably, including shared peptides (in green), and thus forming protein groups with multiple accessions led to about 200 more identified protein groups, but this gain disappears when using minimum 3 unique peptides in these simulations since most canonical proteins from the human proteome have only very few common peptides (Fig. 3B).

The number of detectable peptides per protein (all tryptic peptides with sequence length within our pre-defined range of 7-30 residues) was found to influence which proteins were quantified and even more to which proteins were found to be differentially regulated (Fig. 3C, FDR of PolySTest ≤ 0.05). This showed that protein sequences with more tryptic peptides are more likely to, for example, become biomarker candidates, introducing a considerable bias to proteomics studies. In our simulations, this effect was not further exacerbated when filtering for a minimum number of detected unique peptides.

The fold-change error of protein groups, when compared to the ground truth, is higher when using shared peptides for the quantification of protein groups with less than 4 peptides (Fig. 3D, green trace). But the statistical performance did not uniformly improve for higher minimum numbers of peptides used for quantification (Fig. 3E-F). The area under the ROC curve for protein-level differential analysis and the true positive rate (TPR) at an FDR threshold of 0.05 showed modest improvements, despite the removal of protein groups with low numbers of quantified peptides. Increasing the threshold to 2 peptides per protein provided the most increase in true positives as it reduced the number of proteins based on wrongly identified peptides (Fig. 3G).

Notably, the mean fold-change error of proteins with known differential abundance increased steadily with stricter filtering (min. number of peptides between 5 and 20 Fig. 3E), a counterintuitive observation given the common assumption that more quantified peptides per protein should yield more accurate quantification. One plausible explanation could be that proteins quantified with more peptides have higher chances of being quantified with wrongly identified peptides (Fig. 3G).

In these simulations, while increasing the minimum number of unique peptides per protein improves structural coverage and may intuitively seem to enhance confidence, it does not necessarily translate into better quantitative or statistical performance.

We extended the comparison of the impact of different minimum numbers of peptides for different methods to summarize the quantitative values from peptide to protein levels (Suppl. Fig. 2). There, the general trend was that there were only slight differences between the methods except for taking the sum on an absolute scale which showed lower performance.

### Impact of using multiple replicates

ProteoMaker can be used to estimate the statistical consequences of different experimental designs. It is known that higher numbers of replicates increase peptide and protein coverage across conditions, and improve quantification and statistical performance. To quantify this effect on the simulated baseline data sets, we ran twelve simulations each for different numbers of replicates. To account for variations in the output from the simulations, we repeated each simulation 10 times as above.

Figure 4 shows that higher numbers of replicates increased the number of quantified peptidoforms and protein groups (Fig. 4A-B), but also resulted in a higher proportion of missing values per peptidoform (Fig. 4C). With these simulations, increasing the number of replicates from two to three or four increased the depth of protein detection. This was correlated with better statistical outputs (Fig. 4D-E) and increased the percentage of detected true positives (TPR) from less than 1% (2 replicates) to nearly 50% (20 replicates), thus emphasizing the strength of increasing the number of replicates. While this increase is expected, ProteoMaker allows to quantify the expected changes of these main metrics. One reason for the stronger increase of the performance metrics in the range of 2-5 replicates can be understood by observing the average standard deviation of protein quantifications across replicates, considering only the proteins differentially regulated according to ground truth (Fig. 4F). For normally distributed data, the conventional sample standard deviation is downward biased at small sample sizes, with the bias being particularly pronounced for fewer than five observations. This can lead to an apparent increase in within-replicate similarity when replicate numbers are small ^28^. This also shows that comparisons of standard deviations and coefficients of variance across few replicates need to be considered with care. We ran simulations with lower and higher levels of noise added during the simulated MS data acquisition process (Suppl. Fig. 3) and observed similar trends as in Figure 4.

**Figure 4:**
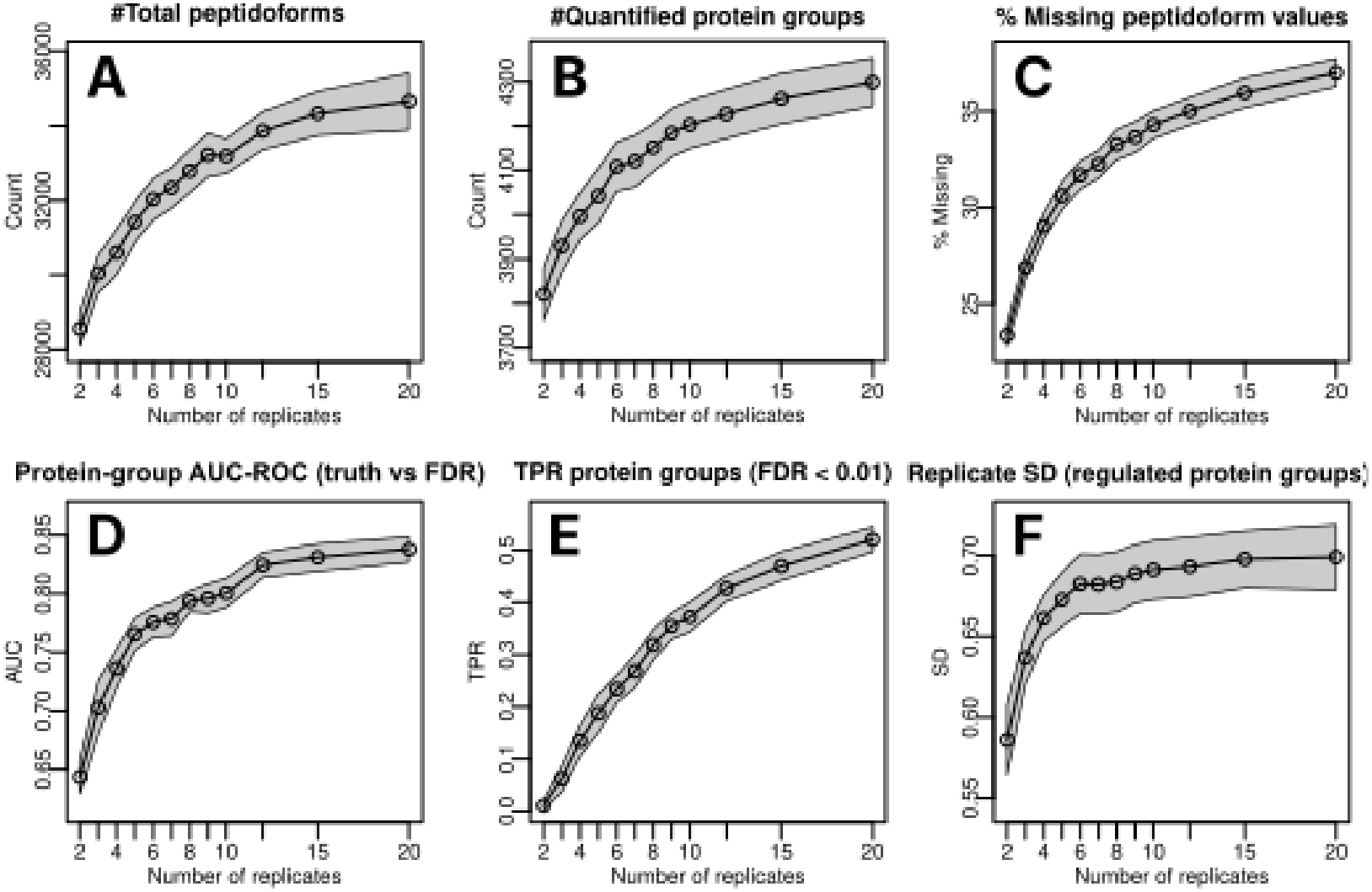
Adding replicates increases coverage and sensitivity of the statistical analysis of differentially abundant proteins. Twelve different simulations were generated with the baseline parameter set with varying number of replicates (2 to 20) (*n* = 10; full set of parameters available in Supplementary Table 3). For each simulation, we report the mean and standard deviation of: the total number of identified unique peptidoforms (**A**); the number of protein groups (**B**): the percentage of missing values in the full peptidoform table (**C**); the AUC-ROC of the statistical analysis (**D**); the sensitivity of the statistical analysis as the TPR for a statistical FDR < 0.01 (**E**); and the average of protein group standard deviations calculated over the replicated values of an experimental condition, considering only the proteins differentially regulated according to ground truth (**F**).

### Impact of oxidized proteoforms

The large-scale characterization of PTM behavior is mostly based on MS-based proteomics experiments often yielding thousands of PTMs per sample. However, modifications such as oxidations of methionine do not necessarily originate from biological signals but can also represent sample preparation artifacts. To simulate the effect of additional proteoforms – here oxidized proteins – on the baseline simulation, we introduced different fractions of oxidized proteoforms. Among these, some were set to be differentially regulated as ground truth, and had a different quantitative behavior than the non-modified version of the protein. Such an increase of oxidized proteoforms can resemble both a large number of oxidations from the sample preparation as well as a higher number of proteoforms changing their abundance in the biological comparison, e.g. caused by the treatment of the cells.

Standard bottom-up experiments, such as the ones simulated here, are only capable of capturing changes on the peptide level, and therefore peptidoform abundances stand for the combined changes of multiple, differently behaving proteoforms. Here, we investigate how much the overall output of an experiment is affected by an increasing amount of oxidized proteoforms, and compare two different approaches common in the data analysis: inference and summarization of protein group signal from (i) non-modified peptides only, (ii) all peptides of the protein group (Fig. 5). Here, we restricted the inference to peptides that uniquely identified a protein.

**Figure 5:**
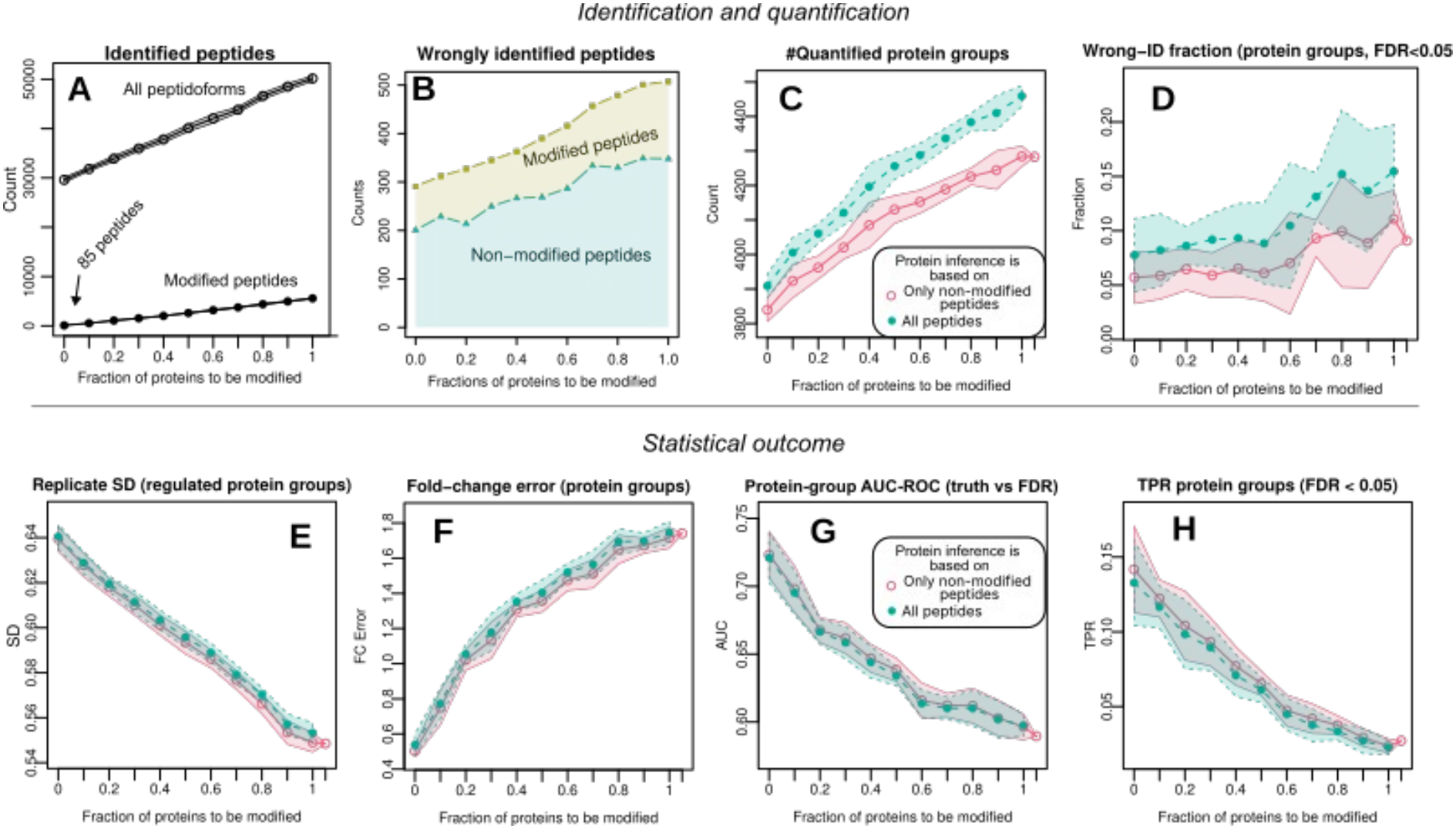
Effect of increasing amounts of oxidations on statistical tests for differential abundance. Twenty different simulations were generated with the baseline parameter set and increasing presence of oxidised methionines (Suppl. Table 3), using only non-modified peptides or all peptides for protein inference (n = 10). For each simulation, we report the mean and standard deviation of: the total number of only modified, or all identified peptidoforms (**A**); the number of wrongly identified peptidoforms in one representative simulation for non-modified or only modified peptidoforms (**B**); the number of quantified protein groups (**C**); the fraction of protein groups quantified among the protein groups with a statistical FDR ≤ 0.05 (D) ; the protein group standard deviations per condition among the protein groups with all proteoforms regulated in the ground truth (**E**); the protein group log2-transformed fold change errors of protein groups with at least one proteoform regulated in the ground truth (mean squared difference between measured log2 fold change and the average proteoform-level log2 fold change inferred from the contributing protein accessions in the ground truth) (**F**); the protein groups AUC-ROC of the PolySTest analysis (**G**); the TPR obtained after statistical analysis with a FDR threshold of 0.05 (**H**).

Figure 5A shows that both the number of modified and non-modified peptides increase with increasing occurrence of oxidation. A particularly interesting aspect is the presence of 85 modified peptides even when the ground truth did not include any oxidized proteoform. These are due to wrongly identified peptidoforms, since allowing modifications in the database search space increases the chance to falsely identify modified peptides as well as non-modified peptides (see also Fig. 5B). Including more PTMs in the simulated data, such as phosphorylation sites on Serines, Threonines and Tyrosines, therefore increases the proportion of wrong identifications of modified peptides (Suppl. Fig. 4). While ProteoMaker simulations simplify the wrong identification to a random selection from the entire search space, and thus do not perfectly reproduce the peculiarities of a real database search, we can assume this trend to be present in real analysis. Figure 5C shows a steady increase of the number of quantified protein groups with more oxidations in the simulations. This is amplified when including modified peptides in the protein group quantification (green trace). However, part of these quantifications are based on wrongly identified peptides (Fig. 5D).

We also observe different trends for the within-replicate SD of protein groups (Fig. 5E) and fold-change accuracy (squared difference between measured protein-group log2 fold changes and the fold-change average of the contributing proteoform-level regulation entries, Fig. 5F). To remove the dilution due to non-changing proteoforms, we selected only the protein groups that were regulated: the within-replicate SD was calculated only for protein groups that had all their proteoforms regulated according to ground truth, and mean fold-change accuracy was calculated only with protein groups matching at least one proteoform regulated in the ground truth. Using more peptides per protein for the summarization results in more accurate quantitative averages per protein group, but introduces more peptidoforms that are shared between proteoforms, which leads to a higher error in the protein quantifications (Suppl. Fig. 5). Therefore, although replicate similarity remains a useful measure for quality control, it does not account for the impact of having multiple proteoforms contributing to protein abundance calculations. This results in worse performing statistical outputs, visible in the decrease of AUC-ROC and TPRs (Fig. 5G-H). Relying on non-modified peptides for protein summarization only leads to slight improvements but does not bring large gains as non-modified peptides can still match multiple proteoforms.

### Phosphorylation occupancy calculation

We used ProteoMaker to explore the feasibility of calculating phosphorylation site occupancy from simulated phosphoproteomics data in a way that no experimental data allows, since the simulations provide a proteoform-level ground truth. We generated an *in-silico* data set with a little-to-no noise proteoform quantity matrix to calculate ground-truth occupancies. Then, the simulation was performed with neither added noise nor loss to estimate our ability to calculate accurate occupancies in an ideal scenario (see Supp. Table 3 for simulation parameters). The outputs of the simulated MS runs were used to calculate occupancies as described in the material and methods (similar to the original implementation in refs.^7,9^). Importantly, (i) protein summarization was performed using the mean value of all accession-specific, unique and non-modified peptides excluding the peptides that were also identified with a phosphorylation site in the data set; and (ii) only mono-phosphorylated peptides were considered (when several peptidoforms contained the same site because of missed cleavages, their fold changes were averaged).

The “cleanest” simulation was performed with a ground truth where 50% of the protein accessions are phosphorylated, and these only exist in two states: phosphorylated and non phosphorylated (Fig. 6A, left panel). Increasing the value of the parameter controlling the generation of multiple modified proteoforms per protein accession (PropModProt) increases the number of modified proteoforms per accession, thereby increasing the chances of multiply phosphorylated peptides to contain sites with different regulation profiles between the two conditions. We verified that all the phosphorylation sites were present on only one proteoform in the first simulation (PropModProt = 1), whereas 49% to 83% of the sites were present on more than one proteoform in the other simulations with PropModProt ranging from 2 to 5. An average of 56% of the ground truth phosphorylation sites were present in the simulation outputs (182,126 in average per simulation; including 147,829 sites with a calculated occupancy between 0 and 1).

**FIgure 6:**
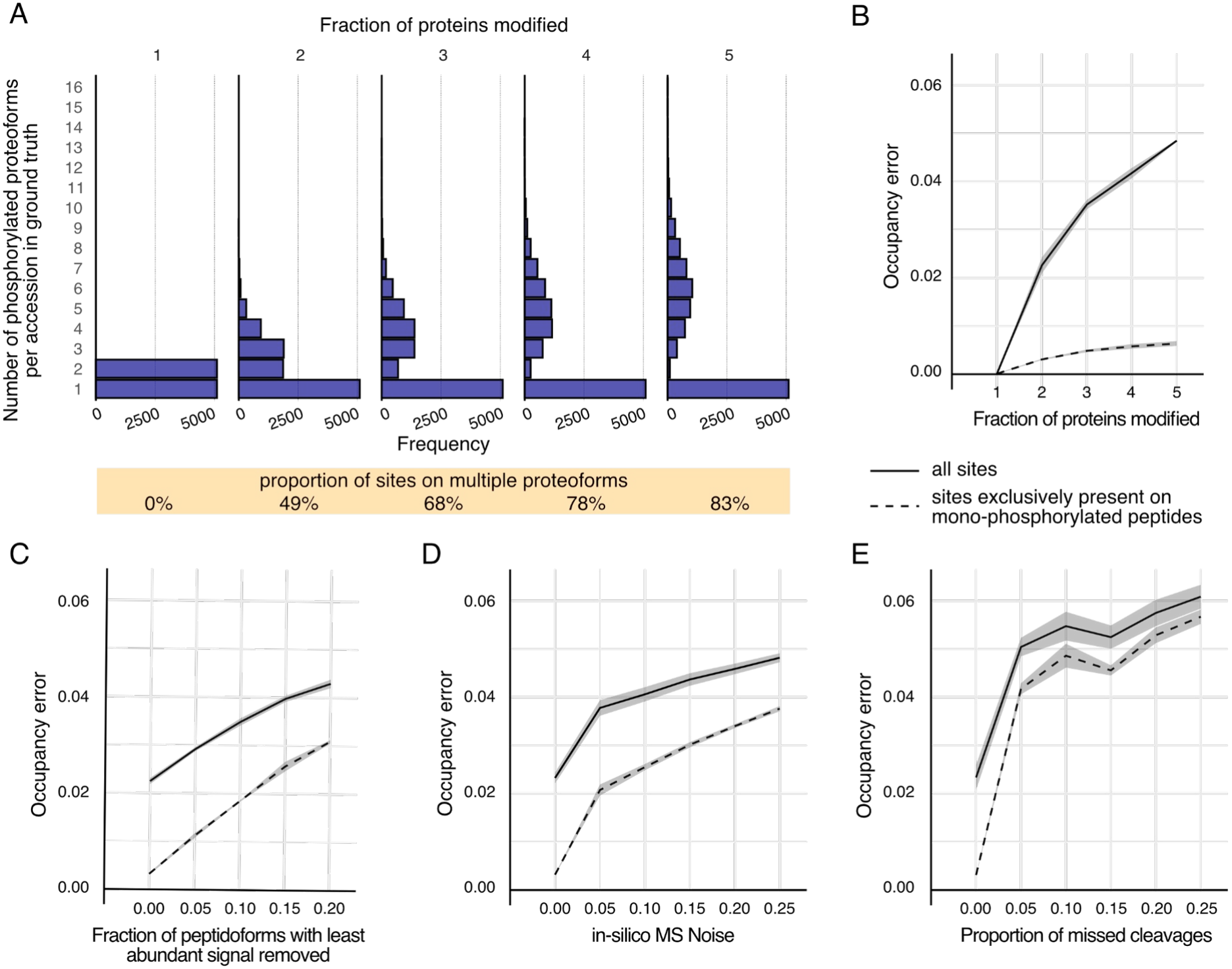
Evaluation of occupancy calculation accuracy. Simulations were generated with a parameter set generating phosphorylated proteoforms with minimum noise and minimum loss (see Suppl. Table 3) (n = 3). **A**) Histogram of the number of proteoforms per protein accession in the ground truth when increasing the proportion of modified forms per protein in the simulations. The value of the parameter PropModPerMod and the resulting percentage of sites present on multiple proteoforms are indicated above and below each plot, respectively. **B**-**E**) Mean occupancy error (mean of square residuals between occupancies calculated in condition 1 with data from the simulation *vs* ground truth) and SD (grey areas) on simulations with varying values for the proportion of modified forms per protein (**B**, same simulations as in **A**), least abundant loss (**C**), noise (**D**), and proportion of missed cleavages (**E**). Errors are presented for all calculated occupancies with values between 0 and 1 (solid lines), and the subset calculated exclusively with sites exclusively present on mono-phosphorylated peptidoforms (dashed lines). The proportion of modified forms per protein was set to 2 for C-D.

As expected, occupancy values calculated from simulations with one modified proteoform per accession were well aligned with the ground truth occupancies in an artificial situation where there is no noise coming from the simulation of the sample preparation or MS acquisition (Suppl. Fig. 6B). Increasing the number of proteoforms per accession increased the occupancy error (Fig. 6B, solid line). Interestingly, occupancy error distributions became bimodal, separating the sites stemming from proteins with one modified proteoform showing accurate occupancy estimation from sites coming from proteins with more than two different proteoforms.

With ProteoMaker, we can explore the peptidoform data to identify the sub-group of sites with high occupancy accuracy (visible on the left in the distributions shown in Supp Fig. 6B). To apply data filtering that is possible without using knowledge about the ground truth, therefore being applicable on experimental data, we compared occupancy errors obtained for sites found on mono-phosphorylated peptides only, or also present on multiply modified peptides. High occupancy was observed for sites exclusively present on mono-phosphorylated peptide(s), and never found quantified through a peptidoform containing another additional site (Suppl. Fig. 6C and Figure 6B, dashed line). This subset of sites represents 25% of the calculated occupancies (Supplementary Figure 6A, in green). Figure 6C-D shows that increasing noise or loss of low-intensity peptidoforms increased the global occupancy calculation error. Here again, considering only sites on mono-phosphorylated peptides improved occupancy accuracy.

We introduced missed cleavages to the simulation to evaluate their impact on occupancy calculation. The parameters were the same as for the simulation outputs presented in Fig. 6A-B with PropModPerProt = 2, but with an increasing proportion of missed cleavages (see Suppl. Table 3 for all associated parameters). This increased the number of missed-cleaved peptidoforms in the output of the simulation (Suppl. Fig. 7B), and the number of phosphorylation sites present on more than one peptide sequence (Suppl. Fig. 7C). Figure 6E shows the occupancy errors when increasing the number of miscleavages, and the corresponding number of sites for which occupancy was calculated based on missed-cleaved peptides is shown in Supplementary Figure 7. The presence of missed cleavages negatively impacted occupancy accuracy more than increasing noise or peptide signal loss (Fig. 6C-D). We observe that even the subset of sites exclusively present on monophosphorylated peptides showed an increased error when having 27% of missed cleaved peptidoforms in the simulation output (dashed line in Fig. 6E, and Suppl. Fig. 7).

This shows that occupancy calculation in bottom-up MS analysis, even in an ideal case with very little noise and signal loss, becomes poorly reliable when the number of proteoforms increases. Nevertheless, Figure 6B-C shows that occupancy calculation remains accurate for most phosphorylation sites on peptides that contain only one phosphorylated residue. Filtering out occupancy values calculated with multi-phosphorylated peptides could thus improve occupancy reliability in published bottom-up data, at the cost of reducing the number of sites for which an occupancy is calculated. In any case, missed cleavages should be avoided when setting up a phosphoproteomics experiment. This use case illustrates how ProteoMaker simulations can be used to explore PTM site occupancy calculations from bottom-up MS data.

## DISCUSSION

This paper presents an R library that simulates bottom-up MS data sets with associated proteoform-level ground truth through a widely customizable pipeline. We show how ProteoMaker can be used to quantify the impact of wrong peptide identification on protein inference and quantification, this impact being mostly driven by single-peptide protein identifications. Nevertheless, the presence of wrongly-identified and thus also wrongly-quantified peptides during signal summarization negatively influences the statistical results and impairs detection of regulated proteins. These findings reinforce the importance of strict control of identification FDR in bottom-up proteomics pipelines and illustrate how ProteoMaker can be employed to explore the threshold beyond which statistical reliability degrades. This can of course be counterbalanced by increasing the minimum number of peptides matched to a protein group for it to be considered, but we show in this work that increasing the number of peptides used for summarization is at the cost of including more peptides matching several differentially regulated proteoforms according to the ground truth inherent in ProteoMaker.

We illustrate how ProteoMaker can be used to estimate statistical power from simulated data, and to explore peptidoform data sets generated from a known ground truth with multiple modified proteoforms. As expected, current protein summarization algorithms are challenged by the increase of proteoform complexity due to modifications, and this is not entirely alleviated by exclusion of the modified peptides from the summarization step.

We also benchmarked PTM site occupancy calculation using very “clean” simulated data sets of *in-silico* MS runs, showing that current algorithms for site occupancy calculation are much more accurate for phosphorylation sites present only on mono-phosphorylated peptides. To our knowledge, ProteoMaker is the only simulation tool that allows matching peptidoform matrices back to their original proteoform quantities. This makes it a great asset to explore new strategies for occupancy calculation from bottom-up MS data, and to benchmark promising approaches that derive proteoform-level information from bottom-up MS data ^29^ ^30^.

Conducting *in silico* experiments has its limitations. The accuracy of the simulation depends on the programmer’s knowledge and ability to model the complexity of the system. The more complex the system, the more challenging it becomes to accurately simulate all aspects of an experiment. ProteoMaker’s high degree of customizability allows users to tailor the simulated data to their specific requirements. However, the usability of the toolset relies on specialist knowledge and a very good understanding of the experiment that wishes to be simulated ^31^. For example, to generate data that reflects a real-life experiment, one needs to know the level of contamination and noise introduced at each step of sample preparation, as well as the characteristics and limitations of the analytical instruments used. One would also need to have a list of the relative quantities of the proteoforms in the sample, and information about the efficiency of the protein digestion process. That being said, we consider ProteoMaker a powerful tool to test specific aspects of data analysis that need a full control of some aspects of the data.

ProteoMaker represents a valuable tool for use cases not presented in this manuscript, such as teaching material to illustrate the impact of numerous experimental settings on both data analysis performance and biological results. It can be used to quantify the consequence of noise or missing values on statistical methods. It also represents a great resource for developing tools for which benchmark data sets are not available. We furthermore consider ProteoMaker a powerful tool to assist the development of computational methods that address proteoform identification and quantification.

## MATERIAL AND METHODS

ProteoMaker is available via an R package that allows running several simulations in a batch, using a defined set of parameters. Furthermore, we provide a web application to easily run single simulations without coding skills, and get the output data.

### Shiny Application

This application can be run as part of the R package, via a docker container or directly on our web server: https://computproteomics.bmb.sdu.dk/app_direct/ProteoMaker. To gain time, ProteoMaker collects the results of every simulation it performs. It stores the output from the different steps of the simulations via a hashing system that avoids rerunning the same step multiple times. However, the user can still specify to rerun these steps to see the effect of different randomizations.

### R Package

#### Simulation Orchestration and Workflow Execution

For running simulations, the workflow is presented in the vignette. All simulation steps in ProteoMaker are coordinated through a modular and reproducible workflow. This executes a full bottom-up proteomics simulation pipeline by combining user-defined with preset configurations. Parameters are initialized via default values or a YAML file. The parameters are categorized into separate modules, corresponding to major bottom-up MS analysis steps, covering ground truth generation, proteoform abundance, digestion, MS simulation, data analysis and calculating benchmarking metrics. Simulation-wide settings such as file paths, parallel backends, and output destinations can be configured separately. The five modules currently in ProteoMaker are:

**1. Proteoform Generation**: Imports protein sequences, selects modifiable proteins, introduces PTMs, and stores annotated proteoforms.

**2. Abundance Simulation**: Assigns condition-specific quantitative profiles with optional differential regulation.

**3. In Silico Digestion**: Simulates enzymatic cleavage and aggregates peptide-level outputs.

**4. Mass Spectrometry Simulation**: Applies intensity noise, detectability filtering, dropout, misidentifications, and PTM localization errors.

**5. Statistical Testing and Benchmarking** : This optional module summarizes protein intensities, applies differential tests, and evaluates performance against ground truth.

The simulation of multiple experiments is customized by generating all valid parameter combinations across the defined modules, thereby allowing the easy execution of multiple simulations with different parametrizations.

To avoid redundant computation, all intermediate outputs are hashed via MD5 checksums and stored locally in modular RData files. This enables automatic reuse of previously computed simulation modules unless specified. Users can retrieve simulation outputs for every module, and visualize the large range of benchmarking metrics.

#### Generation of Proteoform-Centric Ground Truth

ProteoMaker generates artificial proteoform-level ground truth by importing protein sequences from a user-defined FASTA file^32^, optionally constrained by a protein list. A user-specified fraction of proteins is sampled to represent the set of proteins expressed. Proteins with modifiable residues (e.g., S, T, Y for phosphorylation) are selected for PTM assignment using a Poisson-based model that considers given modification types, residue preferences, and modification site distributions. ProteoMaker generates multiple proteoforms per protein and annotates them with type, position, and abundance. Regulation patterns are assigned to a subset with user-defined or random amplitudes, and abundances are sampled from a log-normal distribution.

#### In Silico Digestion and Peptide Mapping

ProteoMaker performs enzymatic digestion using customizable cleavage rules (e.g., for trypsin, chymotrypsin, lysC). Missed cleavages are modeled probabilistically, and peptides are filtered by given length and mass. The quantitative signal of the cleaved peptides is split across the missed-cleaved forms in decreasing proportion, using binomial weights: 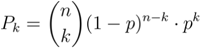, where *k* is the number of miscleavages, *n* the maximum number of considered miscleavages and *p* the probability for miscleavage. PTMs are mapped to peptides with associated mass shifts, and regulation metadata is inherited from parent proteoforms.

#### Peptide Summarization and Detectability

Peptides are grouped by sequence and PTM pattern, with isoleucine converted to leucine since they are indistinguishable in a bottom-up MS analysis. Abundances are summarized in log2 space, and the lowest-abundance peptides are optionally removed. ProteoMaker predicts peptide detectability using the PeptideRanger^33^ model trained on ProteomicsDB.

Here, the peptides are sorted according to their predicted detectability, then filtered using the parameter PercDetectability.

#### Enrichment Simulation

To simulate PTM enrichment workflows, ProteoMaker splits peptides into enriched and non-enriched fractions based on the selected modification. Modified peptide intensities are adjusted, and enrichment efficiency is enforced by removing unmodified peptides. Additional stochastic losses and Gaussian noise model enrichment variability.

#### In Silico Mass Spectrometry Analysis Simulation

ProteoMaker adds normal-distributed noise to intensity values and filters peptides based on detectability scores. To simulate signal dropout, a fraction of individual intensity values is removed based on intensity-weighted probabilities, giving low-intensity peptides a higher chance to be dropped. False identifications are modeled by introducing wrong matches from the entire pool of peptidoforms from the database through random draws, and PTM mislocalization is simulated by reassigning modifications to alternative candidate residues. Peptides with excessive missing values can be filtered out.

#### Protein Quantification

For protein-level inference, ProteoMaker can exclude modified and non-unique peptides or keep them to contribute to protein inference and summarization. Peptides are grouped by merged accessions, and protein intensities are summarized using either top-3 summation, median polish algorithm, simple summation, median or mean.

#### Statistical Testing

ProteoMaker performs differential analysis using the PolySTest^34^ framework, supporting paired or unpaired designs and multiple methods (limma, Miss_Test, t-test, rank products, permutation test). It constructs condition-replicate matrices and computes log2 fold-changes, p-values, and adjusted FDRs.

#### Benchmarking and Performance Evaluation

ProteoMaker benchmarks statistical outcomes against known simulation truth at the peptide, protein, and PTM levels. It computes ROC curves, AUCs, true and estimated FDRs, and squared deviations from ground truth fold-changes. The software reports dynamic range, missingness, skewness, kurtosis, and standard deviation. It also evaluates PTM-specific metrics including proteoform counts, overlap between peptides and proteins, and paired modified/unmodified peptide ratios. The impact of identification and localization errors is quantified at conventional FDR thresholds (e.g., 0.01, 0.05). For an overview of the benchmarking metrics, see the vignette in the online repository and file https://html-preview.github.io/?url=https://github.com/computproteomics/ProteoMaker/blob/main/vignettes/Benchmarks.html.

#### Site occupancy calculation

The Supplementary Text 3 describes the derivation of the occupancy calculation that is used to calculate PTM site occupancies: 1) from the ground truth proteoform table (based on the quantitative fraction of proteoforms that are decorated with a given site); 2) from the peptidoform table (“MSRun”) using peptidoform signals. In this case, the protein relative quantities are calculated without considering the modified peptides and the non-modified peptides that have the same sequence as any modified peptide found in the same simulation.

## DATA AVAILABILITY

The code used in this project will be available at the official ProteoMaker repository, alongside the full description of the pipeline: https://github.com/computproteomics/ProteoMaker (ZENODO ID: 10.5281/zenodo.22641241). The data and scripts for the analysis of the simulated data associated with the paper are available on zenodo.org (ZENODO ID: 10.5281/zenodo.23497584).

## ACKNOWLEDGEMENTS

We would like to acknowledge the European Bioinformatics Community for Mass Spectrometry (EuBIC-MS), an initiative of the European Proteomics Association (EuPA), for supporting this project.

M.L-P. was supported by the French National Research Agency (ProFI projects: ANR-10-INBS-08 & ANR-24-INBS-0015) and the Novo Nordisk Foundation (NNF14CC0001). E.B. was supported by the Deutsche Forschungsgemeinschaft (DFG, German Research Foundation) under Germany’s Excellence Strategy (CIBSS-EXC-2189-2100249960-390939984). N.D. was supported by the Research Foundation Flanders (FWO) (1S77220N).

ProteoMaker originated as PhosFake. The original project was co-proposed by V. T., M. L.-P. and V. S. for the EuBIC-MS Developers’ Meeting 2020 (github.com/EuBIC/EuBIC2020/issues/8), where the first version was conceptualized by the meeting participants. V.T. would like to acknowledge “This work would not have been possible without the exceptional support of Marija Nišavić and Maša Babović. Thank you”.

## CONTRIBUTION OF THE AUTHORS

Marie Locard-Paulet (Supervision, Conceptualization, Formal analysis, Writing - Original Draft, Visualization, Project administration), Vasileios Tsiamis (Conceptualization, Methodology, Software, Formal analysis, Writing - Review & Editing, Project administration), Kristian Boje Nielsen (Software, Writing - Review & Editing), Eva Brombacher (Conceptualization, Writing - Review & Editing), Nina Demeulemeester (Conceptualization, Software, Writing - Review & Editing), Konrad Krawczyk (Conceptualization, Writing - Review & Editing), Ludwig Lautenbacher (Conceptualization, Writing - Review & Editing),, Veit Schwämmle (Conceptualization, Methodology, Software, Validation, Formal analysis, Investigation, Resources, Writing - Original Draft, Visualization, Supervision, Project administration).

