## Supplementary Figures for "ProteoMaker: proteoform-centric *in silico* model of bottom-up proteomics data"

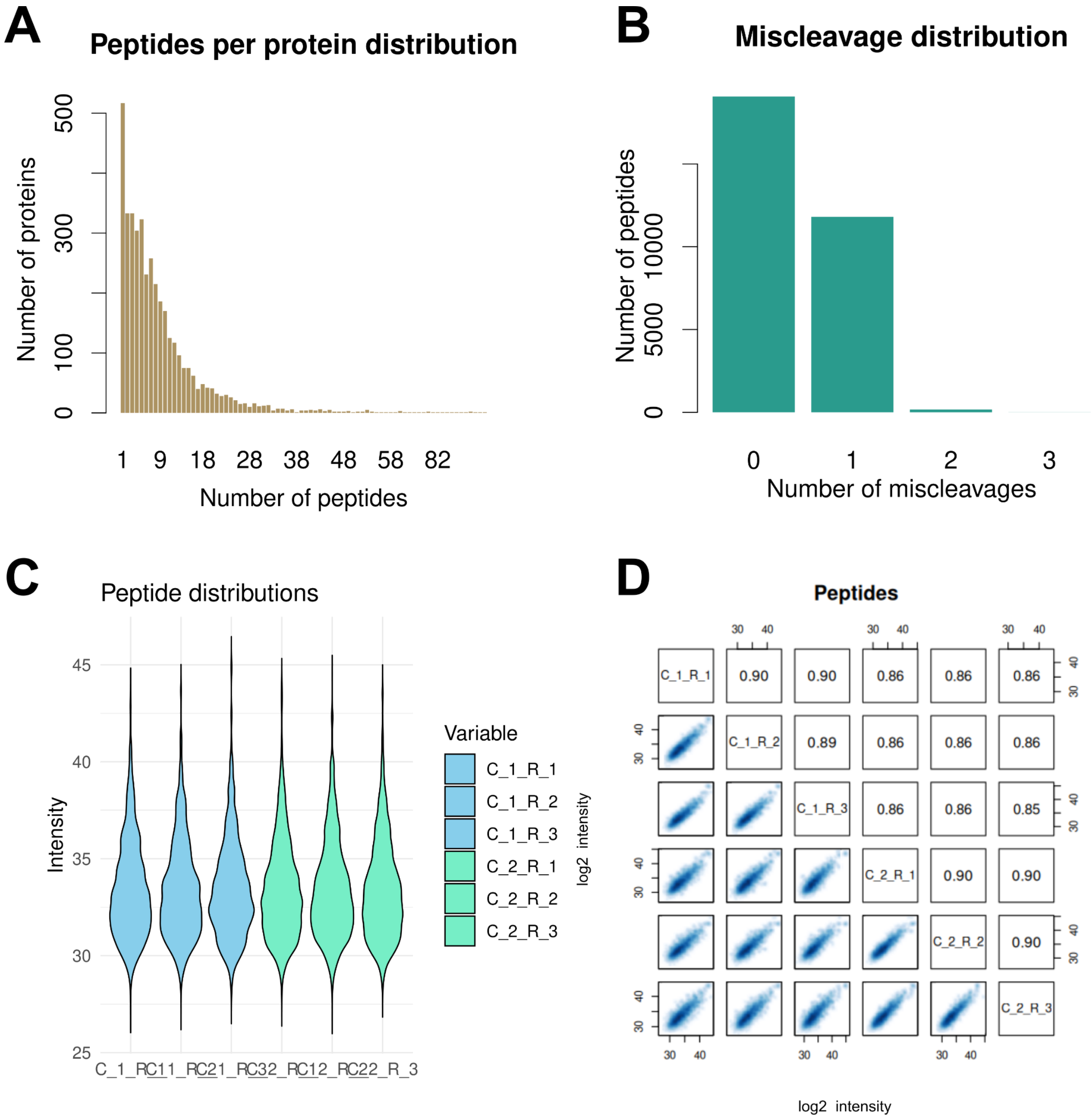



**<u>Supplementary Figure 1:</u> Descriptive plots of the output of a ProteMaker simulation.** **A-B**) Distribution of the number of peptides per protein accession (A) and the number of miscleaved peptides (B) in a representative output of the baseline simulation (see Supplementary Table 1 for the simulation parameters). **C-D**) Classical quality control plots performed on bottom-up analysis outputs: violin plot of the peptidoform signals (C), and their pairwise correlations between simulated runs (D).

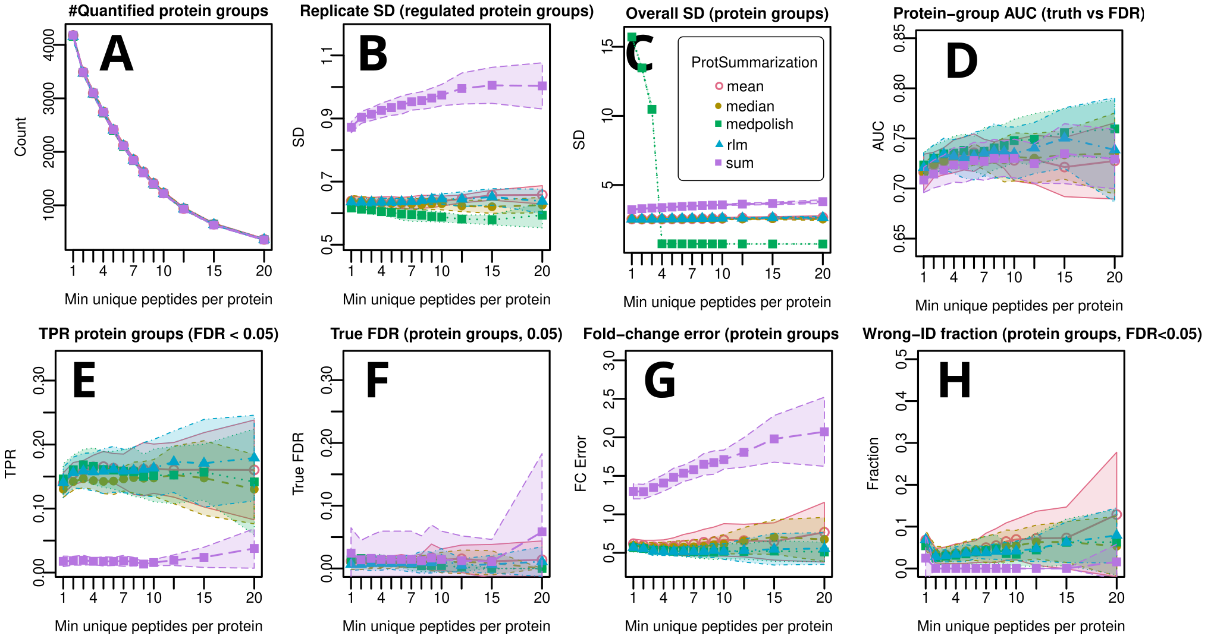


**Supplementary Figure 2**: Comparison of different methods for protein summarization.

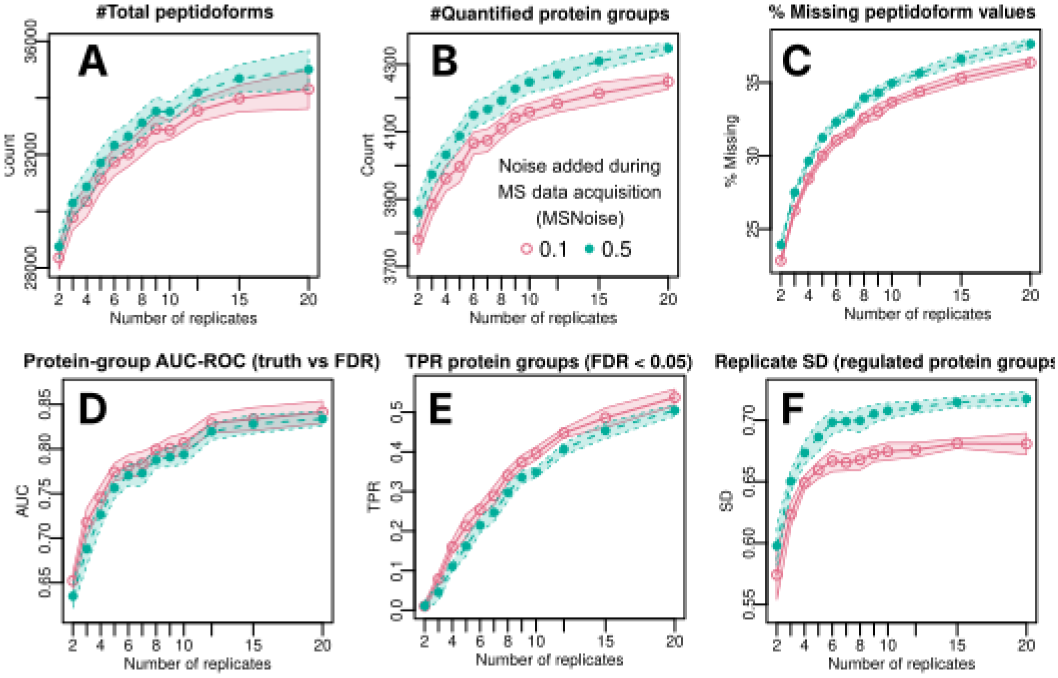


**Supplementary Figure 3: Benchmarking metrics when changing the number of replicates comparing two different levels of added noise during the simulation of MS data acquisition.** The plots show mean and SD of 10 replicate simulations (see Suppl. Table 3).

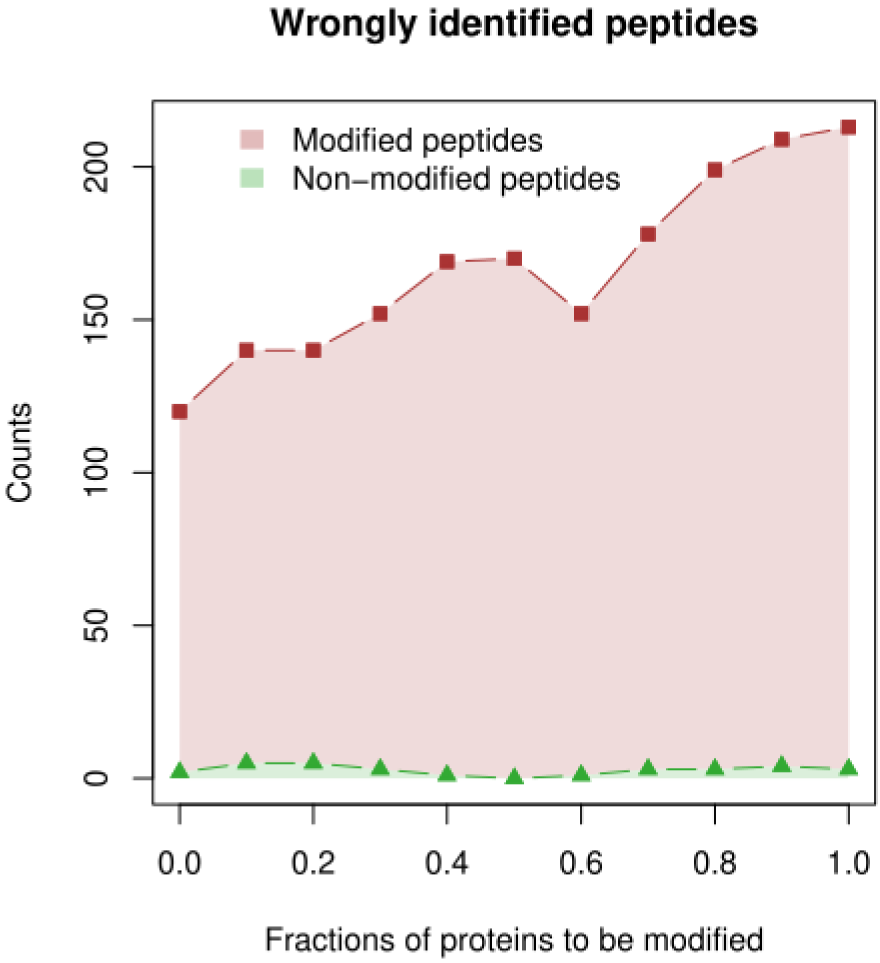


**Supplementary Figure 4: Effect of modified search space size on wrongly identified peptides.** A larger search space with phosphorylations (on residues STY) and oxidations (on residues M) leads to a higher fraction of modified peptides among wrong identifications. See Suppl. Table 3 for the used parameters.

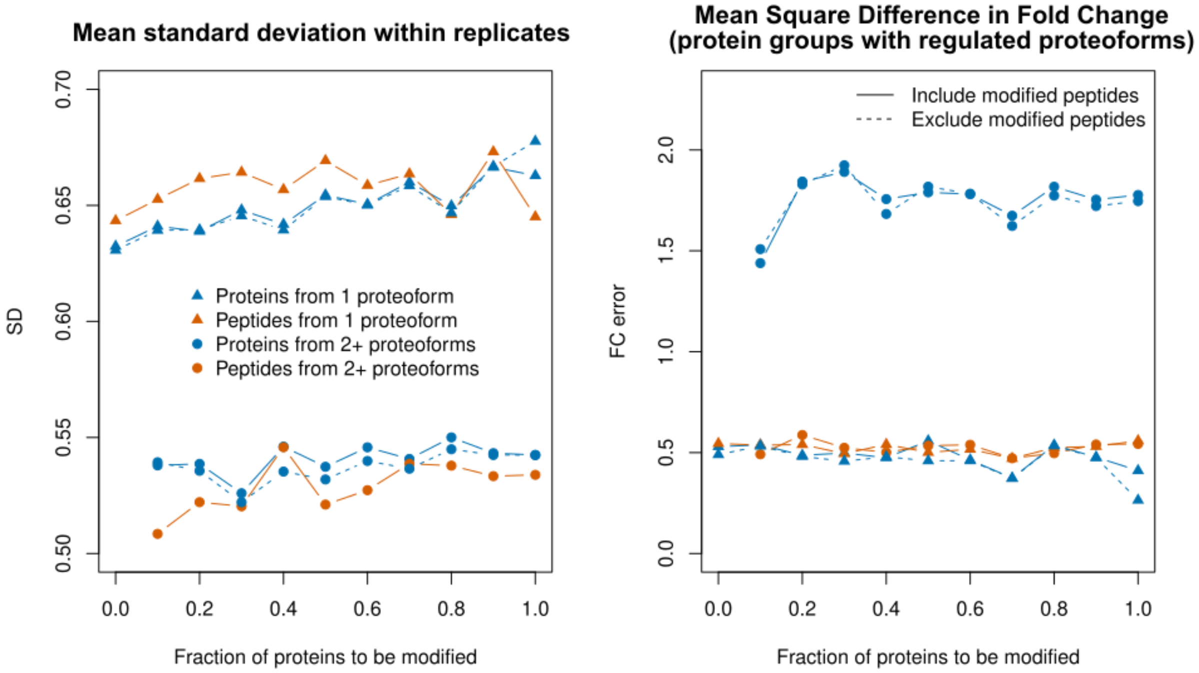


**Supplementary Figure 5: Effect of increasing number of proteoform per protein in the ground truth on the protein summarization output.** Sample similarity, expressed by the mean standard deviation within replicates (left, all peptides/proteoforms), and mean square error in fold-change calculation comparing measured quantification with the ground truth (right, only protein groups and peptidoforms matching a protein accession that has one or more regulated proteoform in the ground truth). Results before and after protein summarization are in orange and blue, respectively. Summarization was performed with all peptidoforms (solid line), and without modified peptides (dashed lines). Parameter values were the same as in Fig. 5.

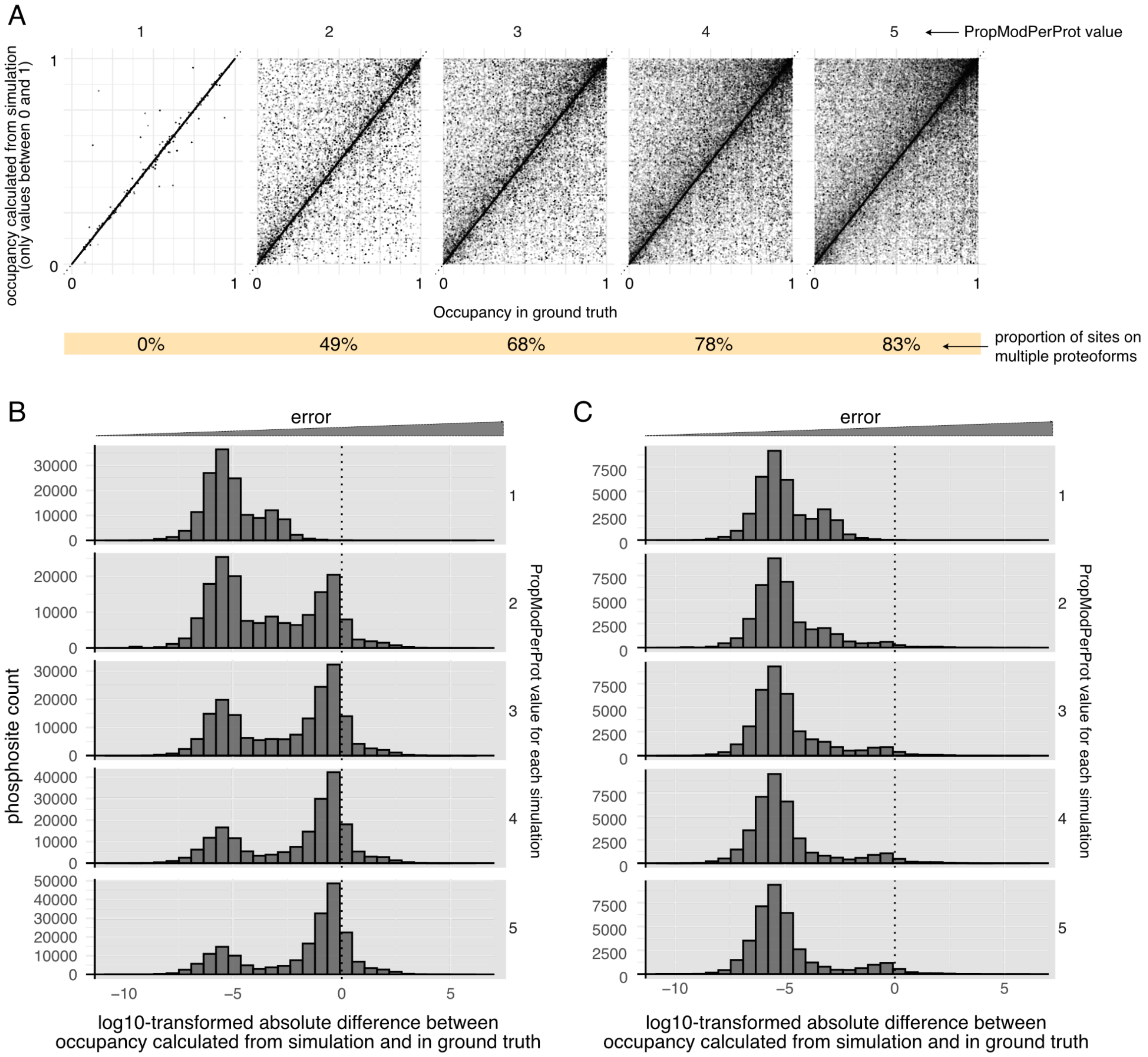


**Supplementary Figure 6**: **Occupancy calculated from simulated output *vs* corresponding ground truth, with increasing proportion of phosphorylated proteoforms. A**) Scatter plots of occupancy values in one condition. The proportion of modified forms per protein (simulation parameter PropModPerProt) and the percentage of sites present on multiple proteoforms are indicated above and below each plot, respectively. **B-C**) Histograms of the log10-tranformed absolute differences between occupancy calculated from the simulation outputs and in ground truth for all phosphorylation sites (B), and only the ones for which occupancy was calculated based on only mono-phosphorylated peptides (C). In all the figures, only the sites with an occupancy value between 0 and 1 are represented.

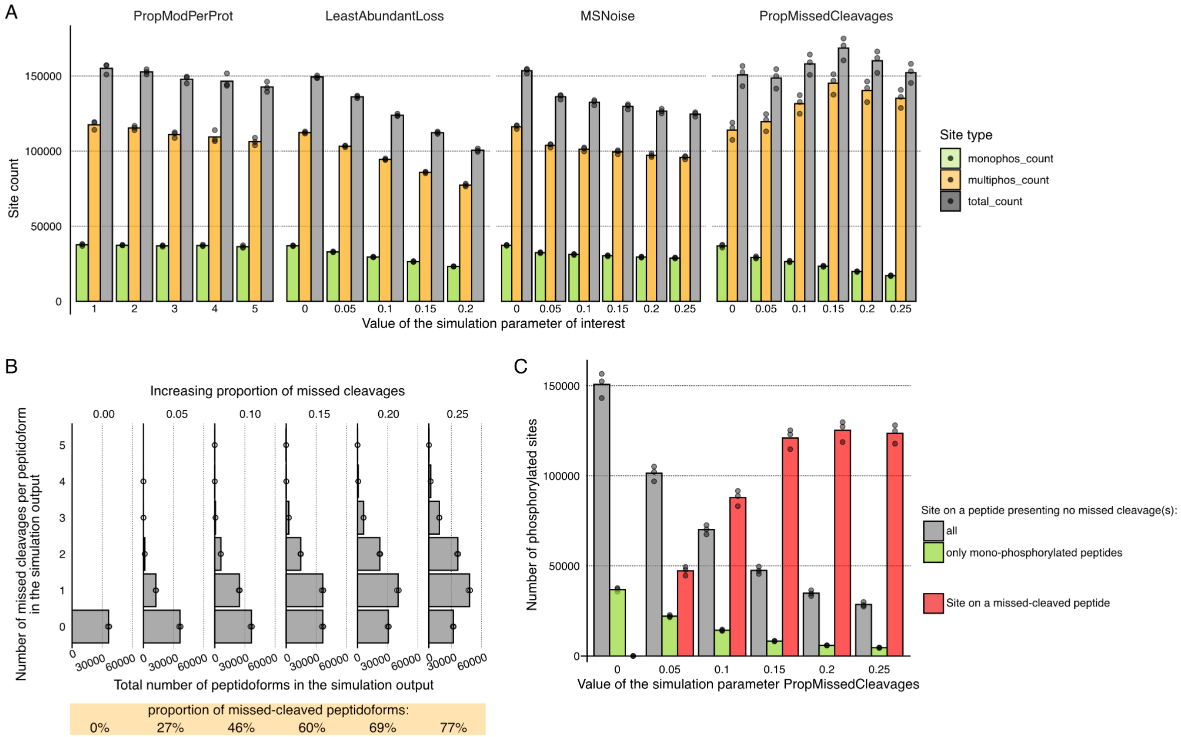


**<u>Supplementary Figure 7:</u> Descriptive plots corresponding to the simulations used for Figure 6. A**) Mean number of phosphorylation sites for each simulation run with different values of the parameter indicated above each panel. The total numbers are in grey, and sites only present on mono-phosphorylated peptides, or present on minimum one multiply phosphorylated peptide are in green and yellow, respectively. We used PropModPerProt = 2 for all the simulation ran with varying values for PropMissedCleavages, MSNoise and LeastAbundantLoss. **B**) Mean number of missed cleaved peptidoforms in the simulation output with increasing value of PropMissedCleavages as indicated over each panel. The proportion of peptidoforms with one missed cleavage or more is indicated in the orange box below the plot. **C**) Mean number of phosphorylated sites depending on the parameter PropMissedCleavages, considering the sites only detected without any missed cleavages (grey), the sites present only on non missed cleaved mono-phosphorylated peptides (green), or the sites on minimum one missed-cleaved peptide form (red). In all panels, 3 simulations were run for each parameter set.
