## Supplementary Text 1 for "ProteoMaker: proteoform-centric *in silico* model of bottom-up proteomics data"

### ProteoMaker Pipeline Parameters

This vignette describes the parameters used by ProteoMaker. The parameters are split into two groups:

- `set_proteomaker()` controls paths, parallelization, and which downstream work is run.
- `def_param()` returns the simulation parameters used by the pipeline stages.

#### Parameter Flow

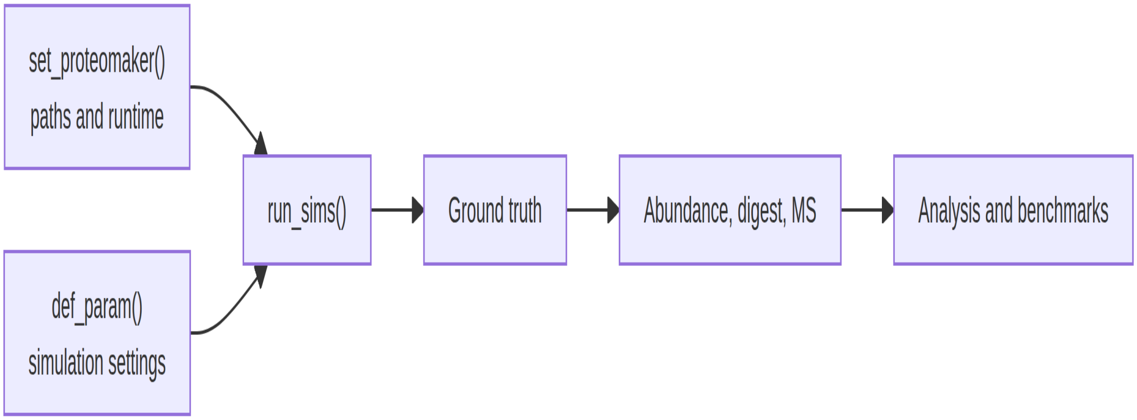


#### Summary

##### Configuration from `set_proteomaker()`

These parameters are not part of the simulation hash. They control where files are read and written, how much parallelism is used, and whether optional downstream steps run.

| Parameter | Default | Purpose |
| --- | ---: | --- |
| `fastaFilePath` | package `Proteomes` folder | Directory containing FASTA files referenced by `PathToFasta`. |
| `resultFilePath` | `SimulatedDatasets` | Output directory for cached simulation stages and benchmark results. |
| `cores` | `2` | Number of CPU cores used by parallel steps. |
| `clusterType` | `PSOCK` | Parallel cluster backend, usually `PSOCK` or `FORK`. |
| `runStatTests` | `TRUE` | Run statistical tests after simulation. |
| `calcAllBenchmarks` | `TRUE` | Calculate benchmark summaries after statistical testing. |

##### Simulation Parameters from `def_param()`

| List | Section | Parameters | Purpose |
| --- | --- | ---: | --- |
| paramGroundTruth | Ground Truth and Experimental Design | 15 | Define the input proteome, experiment layout, expressed proteins, and PTM ground truth. |
| paramProteoformAb | Proteoform Abundance | 8 | Generate quantitative proteoform abundances and regulation patterns. |
| paramDigest | Digestion and Sample Preparation | 12 | Digest proteoforms and optionally simulate PTM enrichment or sample preparation losses. |
| paramMSRun | MS Run and Search | 7 | Simulate detection, missing values, instrument noise, false IDs, and localization errors. |
| paramDataAnalysis | Data Analysis | 5 | Control protein summarisation and statistical testing. |

##### Section Map

| List | Section | Parameters |
| --- | --- | ---: |
| paramGroundTruth | Experimental Design | 3 |
| paramGroundTruth | Ground Truth Data | 10 |
| paramGroundTruth | Input Data | 2 |
| paramProteoformAb | Proteoform Quantities | 8 |
| paramDigest | Enzymatic Digestion | 6 |
| paramDigest | Sample Preparation | 6 |
| paramMSRun | MS Run | 4 |
| paramMSRun | MS Search | 2 |
| paramMSRun | MS Search Results Filter | 1 |
| paramDataAnalysis | Protein Summarization | 4 |
| paramDataAnalysis | Statistical Testing | 1 |

#### Using the Parameters

Use `set_proteomaker()` once for runtime configuration and `def_param()` for the simulation design.

```r
config <- set_proteomaker(
  fastaFilePath = system.file("Proteomes", package = "ProteoMaker"),
  resultFilePath = file.path(tempdir(), "SimulatedDataSets"),
  cores = 1,
  clusterType = "PSOCK",
  runStatTests = TRUE,
  calcAllBenchmarks = TRUE
)

Param <- def_param()
Param$paramGroundTruth$PathToFasta <- "fasta_example.fasta"
Param$paramGroundTruth$NumCond <- 2
Param$paramGroundTruth$NumReps <- 3
```

Each top-level element in `Param` corresponds to one pipeline stage. Parameters can be vectors; `run_sims()` expands them into combinations.

#### `set_proteomaker()` Configuration

##### Paths

| Parameter | Description |
| --- | --- |
| `fastaFilePath` | Directory containing FASTA files. `PathToFasta` values from `Param$paramGroundTruth` are resolved relative to this directory. |
| `resultFilePath` | Directory used for saved stage files, retrieved simulations, and benchmark tables. The directory is created if needed. |

##### Runtime

| Parameter | Description |
| --- | --- |
| `cores` | Number of cores used by parallelized steps. Larger values can substantially increase RAM use. |
| `clusterType` | Parallel backend. `PSOCK` is portable; `FORK` can be faster on Unix-like systems but is not available everywhere. |
| `runStatTests` | If `FALSE`, simulation can stop before statistical testing and occupancy/benchmark calculation. |
| `calcAllBenchmarks` | If `TRUE`, benchmark metrics are calculated after statistical testing. |

#### `def_param()` Simulation Parameters

The tables below follow the actual top-level lists returned by `def_param()`. Defaults and ranges are read from `inst/config/parameters.yaml`.

##### `paramGroundTruth`: Ground Truth and Experimental Design

Define the input proteome, experiment layout, expressed proteins, and PTM ground truth.

##### Experimental Design

| Parameter | Default | Range | Description |
| --- | --- | --- | --- |
| ProteoMakerVersion | dev | NA - NA | Keeping version to ensure reproducibility. Automatically set when running simulation. |
| NumCond | 2 | 1 - 10 | Number of conditions. |
| NumReps | 3 | 1 - 10 | Number of replicates. |

##### Input Data

| Parameter | Default | Range | Description |
| --- | --- | --- | --- |
| PathToFasta | fasta_example.fasta | NA - NA | Path to input FASTA file. |
| PathToProteinList | NA | NA - NA | Path to input protein list (optional). |

##### Ground Truth Data

| Parameter | Default | Range | Description |
| --- | --- | --- | --- |
| PercExpressedProt | 1 | 0 - 1 | Fraction of expressed proteins from fasta file. |
| FracModProt | 0 | 0 - 1 | Fraction of proteins selected to be modified (0 for none, 1 for all). |
| PropModPerProt | 1 | 0 - 500 | Multiplier for generating additional modified proteoforms per selected protein. Values >= 1 create distribute that many independently modified proteoforms per protein. |
| PTMMultipleLambda | 0 | 0 - 10 | Lambda for the truncated Poisson distribution (truncated to [1, N]) controlling the number of modification sites per proteoform. |
| RemoveNonModFormFrac | 0 | 0 - 1 | Fraction of modifiable proteins for which the unmodified proteoform is removed. |
| PTMTypes | NA | NA - NA | Types of post-translational modifications (PTMs). Use a list such as list(mods=c(“ph”) |

| Parameter | Default | Range | Description |
| --- | --- | --- | --- |
| PTMTypesDistr | NA | 0 - 1 | Distribution of PTM types. This means how much of which PTM type is present. Given as named list of values that sum up to 1.0. |
| PTMTypesMass | NA | 0 - 200 | Mass shifts for each PTM type. Also given as named list for the same simulation |
| ModifiableResidues | NA | NA - NA | Residues that can be modified for each PTM type. Given as a named list of strings, each list element representing a PTM type and the residues. |
| ModifiableResiduesDistr | NA | 0 - 1 | Distribution of modifications across residues. Same layout as for PTMTypesDist. |

##### `paramProteoformAb`: Proteoform Abundance

Generate quantitative proteoform abundances and regulation patterns.

##### Proteoform Quantities

| Parameter | Default | Range | Description |
| --- | --- | --- | --- |
| QuantNoise | 0.5 | 0 - 5 | Noise level of quantitative values (standard deviation). |
| DiffRegFrac | 0.3 | 0 - 1 | Fraction of differentially regulated proteoforms. |
| DiffRegMax | 1 | 0 - 10 | Maximum amplitude of difference for differentially regulated proteoforms (log2 scale). |
| UserInputFoldChanges_NumRegProteoforms | 0 | 0 - 1000 | Custom set of regulated proteoforms (optional). Number of regulated proteoforms |
| UserInputFoldChanges_RegulationFC | 0 | -10 - 10 | Custom set of regulated proteoforms (optional). Fold change of regulation. |
| AbsoluteQuanMean | 30.5 | 0 - 100 | Mean for absolute quantification (proteins). |
| AbsoluteQuanSD | 3.6 | 0 - 10 | Standard deviation for absolute quantification (proteins). |
| ThreshRemoveProteoforms | 0 | 0 - 100 | Threshold of absolute quantification values to remove proteoforms. |

#### `paramDigest`: Digestion and Sample Preparation

Digest proteoforms and optionally simulate PTM enrichment or sample preparation losses.

##### Enzymatic Digestion

| Parameter | Default | Range | Description |
| --- | --- | --- | --- |
| Enzyme | trypsin | NA - NA | Enzyme used for digestion (e.g., trypsin). |
| PropMissedCleavages | 0.01 | 0 - 1 | Proportion of peptides with missed cleavages. |
| MaxNumMissedCleavages | 2 | 0 - 10 | Maximum number of missed cleavages per peptide. |
| PepMinLength | 7 | 1 - 50 | Minimum peptide length. |
| PepMaxLength | 30 | 1 - 60 | Maximum peptide length. |
| LeastAbundantLoss | 0 | 0 - 1 | Fraction of least abundant peptides to remove. |

##### Sample Preparation

| Parameter | Default | Range | Description |
| --- | --- | --- | --- |
| EnrichPTM | NA | NA - NA | Post-translational modification (PTM) that will be enriched. |
| EnrichmentLoss | 0.2 | 0 - 1 | Fraction loss of peptides during enrichment. |
| EnrichmentEfficiency | 1 | 0 - 1 | Efficiency of enrichment for modified peptides (fraction). |
| EnrichmentQuantDiff | 0 | -10 - 10 | Quantitative difference (means on log-scale) between enriched and non-enriched peptides in enriched samples. |
| EnrichmentNoise | 0.2 | 0 - 10 | Noise due to enrichment protocol. |
| ModificationLoss | 0 | 0 - 1 | Fraction loss of modified peptides in non-enriched samples during sample preparation. |

#### `paramMSRun`: MS Run and Search

Simulate detection, missing values, instrument noise, false IDs, and localization errors.

##### MS Run

| Parameter | Default | Range | Description |
| --- | --- | --- | --- |
| PercDetectability | 0.25 | 0 - 1 | Keeping the given percentage of peptides according to their predicted detectibility from PeptideRanger predictions (trained on ProteomicsDB). |
| PercDetectedVal | 0.5 | 0 - 1 | Fraction of detected values (replicate/condition). |
| WeightDetectVal | 1 | 0 - 50 | Weights for intensity-dependence of non-detection. |
| MSNoise | 0.25 | 0 - 1 | Noise due to the MS instrument. |

##### MS Search

| Parameter | Default | Range | Description |
| --- | --- | --- | --- |
| WrongIDs | 0.01 | 0 - 0.1 | Fraction of wrong identifications. |
| WrongLocalizations | 0 | 0 - 0.1 | Fraction of wrong localizations. |

##### MS Search Results Filter

| Parameter | Default | Range | Description |
| --- | --- | --- | --- |
| MaxNAPerPep | 100 | 0 - 100 | Maximum number of NA values per peptide allowed. |

#### `paramDataAnalysis`: Data Analysis

Control protein summarisation and statistical testing.

##### Protein Summarization

| Parameter | Default | Range | Description |
| --- | --- | --- | --- |
| SharedPep | FALSE | FALSE - TRUE | Include shared peptides in summariation |
| ProtSummarization | medpolish | NA - NA | Method for summarizing to proteins (sum.top3, median, mean, sum, medpolish or rlm). sum and sum.top3 are on absolute scale, not on log2. |
| MinUniquePep | 1 | 1 - 10 | Minimum number of unique peptides available. |
| IncludeModPep | FALSE | FALSE - TRUE | Include modified peptides in summarization |

##### Statistical Testing

| Parameter | Default | Range | Description |
| --- | --- | --- | --- |
| StatPaired | FALSE | FALSE - TRUE | Whether the statistical testing is paired or unpaired. |

#### PTM Setup Recipe

This minimal phosphorylation setup keeps the unmodified counterpart and creates approximately one modified site per modified proteoform.

```r
Param$paramGroundTruth$FracModProt <- 0.5
Param$paramGroundTruth$PTMTypes <- list(mods = c("ph"))
Param$paramGroundTruth$PTMTypesMass <- list(ph = 79.966331)
Param$paramGroundTruth$PTMTypesDistr <- list(ph = 1)
Param$paramGroundTruth$ModifiableResidues <- list(mods = list(ph = c("S", "T", "Y")))
Param$paramGroundTruth$ModifiableResiduesDistr <- list(
  mods = list(ph = c(S = 0.86, T = 0.13, Y = 0.01))
)
Param$paramGroundTruth$PTMMultipleLambda <- 0
Param$paramGroundTruth$PropModPerProt <- 1
Param$paramGroundTruth$RemoveNonModFormFrac <- 0
```

#### Practical Notes

- Use `set_proteomaker()` for filesystem and runtime settings.
- Use `def_param()` for anything that should define a simulated dataset.
- Keep small parameter grids while testing; each vector-valued parameter multiplies the number of simulations.
- `PathToFasta` names a FASTA file, while `fastaFilePath` names the directory that contains it.
