## Supplementary Text 3 for "ProteoMaker: proteoform-centric *in silico* model of bottom-up proteomics data"

### Estimation of Modification Occupancy from Relative Abundance Changes

#### Model and notation

Consider two experimental conditions, $A$ and $B$, with replicate measurements in each condition. We consider the simple case in which a protein exists in two proteoforms: an unmodified proteoform and a proteoform carrying a single post-translational modification (PTM). The same procedure can be repeated for each PTM when having multiple proteforms and/or multiple PTMs.

Let

- $P$ denotes the total protein abundance in condition $A$,
- $P_u$ denotes the abundance of the unmodified proteoform in condition $A$,
- $P_m$ denotes the abundance of the modified proteoform in condition $A$,
- $r$ denotes the abundance ratio between conditions $B$ and $A$ for the protein,
- $r_u$ denotes the abundance ratio of the unmodified peptide between conditions $B$ and $A$, and
- $r_m$ denotes the abundance ratio of the modified peptide between conditions $B$ and $A$.

When estimating $r$, the modified peptide and its corresponding unmodified peptide are excluded from the protein-level abundance estimate to avoid directly reusing the signals employed for occupancy estimation. In the case of multiple PTMs, all modified peptides and their corresponding unmodified versions are excluded.

The total protein abundance in condition $A$ is

$$P = P_u + P_m. \tag{1}$$

In condition $B$, the abundances of the two proteoforms are $r_u P_u$ and $r_m P_m$, respectively. Consequently,

$$rP = r_u P_u + r_m P_m. \tag{2}$$

Dividing Eqs. (1) and (2) by $P$ gives

$$1 = \frac{P_u}{P} + \frac{P_m}{P} \tag{3}$$

and

$$r = r_u \frac{P_u}{P} + r_m \frac{P_m}{P}. \tag{4}$$

The modification occupancy in condition $A$, denoted by

$$\theta_A = \frac{P_m}{P}, \tag{5}$$

can be obtained by solving Eqs. (3) and (4). Substituting

$$\frac{P_u}{P} = 1 - \theta_A \tag{6}$$

into Eq. (4) yields

$$r = r_u(1 - \theta_A) + r_m\theta_A, \tag{7}$$

and therefore

$$\boxed{\theta_A = \frac{P_m}{P} = \frac{r_u - r}{r_u - r_m} = \frac{r - r_u}{r_m - r_u}}. \tag{8}$$

Equivalently, after normalization by $r_u$,

$$\theta_A = \frac{1 - r/r_u}{1 - r_m/r_u}. \tag{9}$$

Thus, the observed protein-level abundance change $r$ is represented as a weighted average of the abundance changes of the unmodified and modified proteoforms, with the occupancy in condition $A$ providing the corresponding weight.

The occupancy in condition $B$ follows from the abundance of the modified proteoform in condition $B$,

$$\theta_B = \frac{r_m P_m}{rP}, \tag{10}$$

which, using Eq. (8), can be written as

$$\boxed{\theta_B = \frac{r_m}{r}\theta_A = \frac{r_m(r - r_u)}{r(r_m - r_u)}}. \tag{11}$$

#### Estimation from log-transformed measurements

For quantitative proteomics data analyzed on a logarithmic scale, the abundance ratios can be obtained from differences between condition-specific mean log-abundances. Let $M_p^{(N)}$, $M_m^{(N)}$, and $M_u^{(N)}$ denote the mean log-abundances in condition $N$ for the protein, modified peptide, and corresponding unmodified peptide, respectively. Then

$$\log r = M_p^{(B)} - M_p^{(A)}, \tag{12}$$

$$\log r_m = M_m^{(B)} - M_m^{(A)}, \tag{13}$$

and

$$\log r_u = M_u^{(B)} - M_u^{(A)}. \tag{14}$$

The corresponding ratios are obtained by transforming these differences back to the linear scale before applying Eqs. (8)–(11). The base of the logarithm is arbitrary as long as the same base is used consistently. For example, for $\log_2$-transformed measurements,

$$\begin{aligned} r &= 2^{M_p^{(B)} - M_p^{(A)}}, \\ r_m &= 2^{M_m^{(B)} - M_m^{(A)}}, \\ r_u &= 2^{M_u^{(B)} - M_u^{(A)}}. \end{aligned} \tag{15}$$

#### Conditions for a physically valid occupancy estimate

By definition, an occupancy must satisfy

$$0 \leq \theta_A \leq 1. \tag{16}$$

From Eq. (8), this condition is fulfilled if and only if the protein-level ratio $r$ lies between the ratios of the unmodified and modified proteoforms. Thus, either

$$r_m \geq r \geq r_u \tag{17}$$

or

$$r_u \geq r \geq r_m. \tag{18}$$
